# NPTX2 dynamics link ibogaine to inhibitory circuit remodeling and plasticity

**DOI:** 10.64898/2026.12.14.774047

**Authors:** Seung-Eon Roh, Daniel Severin, Min Seok Kim, Touqeer Ahmed, Daeun Gwon, Mira Swartzlander, Kathryn Cheong, Yuelin Lao, Yezi Cho, Sun Kwang Kim, Alfredo Kirkwood, Sang Jeong Kim, Paul F. Worley

**Affiliations:** Department of Neurology, Johns Hopkins University School of Medicine, Baltimore, MD, USA; Department of Neuroscience, Johns Hopkins University School of Medicine, Baltimore, MD, USA; Mind/Brain Institute, Johns Hopkins University, Baltimore, MD, USA; Department of Biochemistry and Molecular Biology, Johns Hopkins Bloomberg School of Public Health, Baltimore, MD, USA; Department of Biomedical Sciences, Seoul National University, Seoul, Republic of Korea; Department of Physiology, Seoul National University, Seoul, Republic of Korea; Department of Physiology, College of Korean Medicine, Kyung Hee University, Seoul, Republic of Korea

## Abstract

We report that ibogaine can reinstate ocular dominance plasticity in mature mouse visual cortex and implicate neuronal pentraxin 2 (NPTX2) trafficking. Three days of monocular deprivation shifted cortical responses toward the open eye, a hallmark of critical-period plasticity. As in the juvenile visual cortex, overexpression of NPTX2, which stabilizes pyramidal inputs onto parvalbumin (PV) interneurons, prevented the shift. Ibogaine induced a rapid loss of synaptic NPTX2, consistent with shedding, and increased microglial uptake of PV postsynaptic material. Chemogenetic PV suppression reproduced this loss, indicating a critical role for PV activity in NPTX2 retention. PV cells were less likely to fire shortly after pyramidal spikes, and pyramidal ensembles became less consistent despite increased calcium activity. By 24 h, local pyramidal-to-PV connectivity was lower, and NPTX2 accumulated at both previously undetected and repeatedly detected sites. These findings suggest that ibogaine relaxes NPTX2-associated constraints on inhibitory recruitment, allowing experience to reshape cortical connectivity.

---

Ibogaine can restore experience-dependent plasticity in adulthood. A single administration reopens the critical period for social reward learning in adult mice.^1^ How ibogaine enables subsequent experience to modify established cortical circuits remains unclear. Its actions at multiple receptors and neurotransmitter transporters motivate a search for circuit mechanisms that link a brief drug exposure to a change in the capacity for plasticity.^2,3^

Visual cortex provides a way to distinguish the effects of drug exposure from the effects of subsequent sensory experience. During the developmental critical period, brief monocular deprivation (MD) shifts cortical responsiveness toward the open eye.^4^ The onset of ocular dominance plasticity (ODP) requires sufficient GABAergic inhibition.^5^ Once this circuitry has matured, MD transiently reduces excitatory recruitment of parvalbumin (PV) interneurons, permitting cortical responses to change.^6,7^ In adults, removing extracellular-matrix constraints can restore susceptibility to deprivation.^8^ An early change in how excitatory neurons recruit inhibition could therefore render a mature circuit responsive to brief MD.

PV recruitment also influences which neurons are active together. Transient disinhibition permits associative learning in sensory cortex,^9^ PV interneurons constrain engram size in the amygdala,^10^ and their coordination of hippocampal activity supports memory consolidation.^11^ Experience itself modifies PV networks.^12,13^ At excitatory inputs onto cortical PV cells, spike-timing-dependent plasticity (STDP) links the order of pyramidal and interneuron firing to changes in synaptic strength under specific neuromodulatory conditions.^14^ These observations raise the possibility that a change in the timing of inhibitory recruitment could alter the organization of a cortical ensemble even when its neurons remain active.

Neuronal pentraxin 2 (NPTX2, also called Narp) is a secreted, activity-regulated protein that clusters AMPA receptors^15^ and supports excitatory recruitment of PV interneurons.^16,17^ NPTX2 forms disulfide-linked assemblies with neuronal pentraxin 1 (NPTX1),^18^ and neuronal pentraxin receptor (NPTXR) anchors the complex at the cell surface. Regulated cleavage of the NPTXR ectodomain provides a mechanism for shedding membrane-associated pentraxins.^19^ Cleaved pentraxin complexes are detectable in cerebrospinal fluid, and extracellular NPTX2 trafficking varies with behavioral state.^20^ Constitutive NPTX2 loss reduces PV excitation and prevents normal ODP, which can be restored by augmenting GABAergic inhibition with diazepam.^21^

Our previous work identified transient loss of synaptic NPTX2 as an early event in juvenile ODP. Brief MD reduces synaptic NPTX2 and eliminates a subset of local pyramidal-to-PV connections. NPTX2 overexpression prevents both disconnection and the subsequent OD shift in juveniles, whereas dominant-negative NPTX2 permits both responses in adults.^22^ NPTX2 also binds C1q and restrains complement-dependent microglial synapse loss.^23^ Together these observations suggest that an acute change in synaptic NPTX2 could link reduced PV recruitment to remodeling of excitatory contacts.

Here we show that three days of MD shifted ocular dominance in ibogaine-treated mature mice and that NPTX2 overexpression prevented this shift. After ibogaine and monocular deprivation, local pyramidal-to-PV connectivity was reduced in both hemispheres. In awake cortex, surface NPTX2 declined rapidly, PV cells were less likely to fire repeatedly after pyramidal spikes and pyramidal ensemble activity became less consistent. PV activity favored NPTX2 retention. As surface NPTX2 recovered, it accumulated at both previously detected and spatially distinct sites. These observations suggest how a transient change in inhibitory recruitment induced by ibogaine might allow sensory experience to reorganize established cortical connectivity.

## Results

### Adult ocular dominance plasticity after ibogaine is blocked by NPTX2 overexpression

We asked whether brief MD could shift ocular dominance in mature visual cortex after ibogaine. We imaged responses to each eye in binocular primary visual cortex (V1) before and after three days of MD in mice aged P104–P121 (Fig. 1a,b). Responses through both eyes decreased in the ibogaine group (n = 10, Fig. 1c), and the ocular dominance index (ODI) shifted toward the open eye (mean change, −0.0840, adjusted P = 0.0393, Fig. 1d). The saline group showed a smaller shift (n = 8, mean change, −0.0371, adjusted P = 0.5398). The between-group comparison of ODI changes gave P = 0.3475 (Extended Data Fig. 1e). In a separate cohort given ibogaine without MD, ocular responses and ODI showed no detectable shift over the same interval (n = 5, Extended Data Fig. 1a–c).

**Figure 1.**
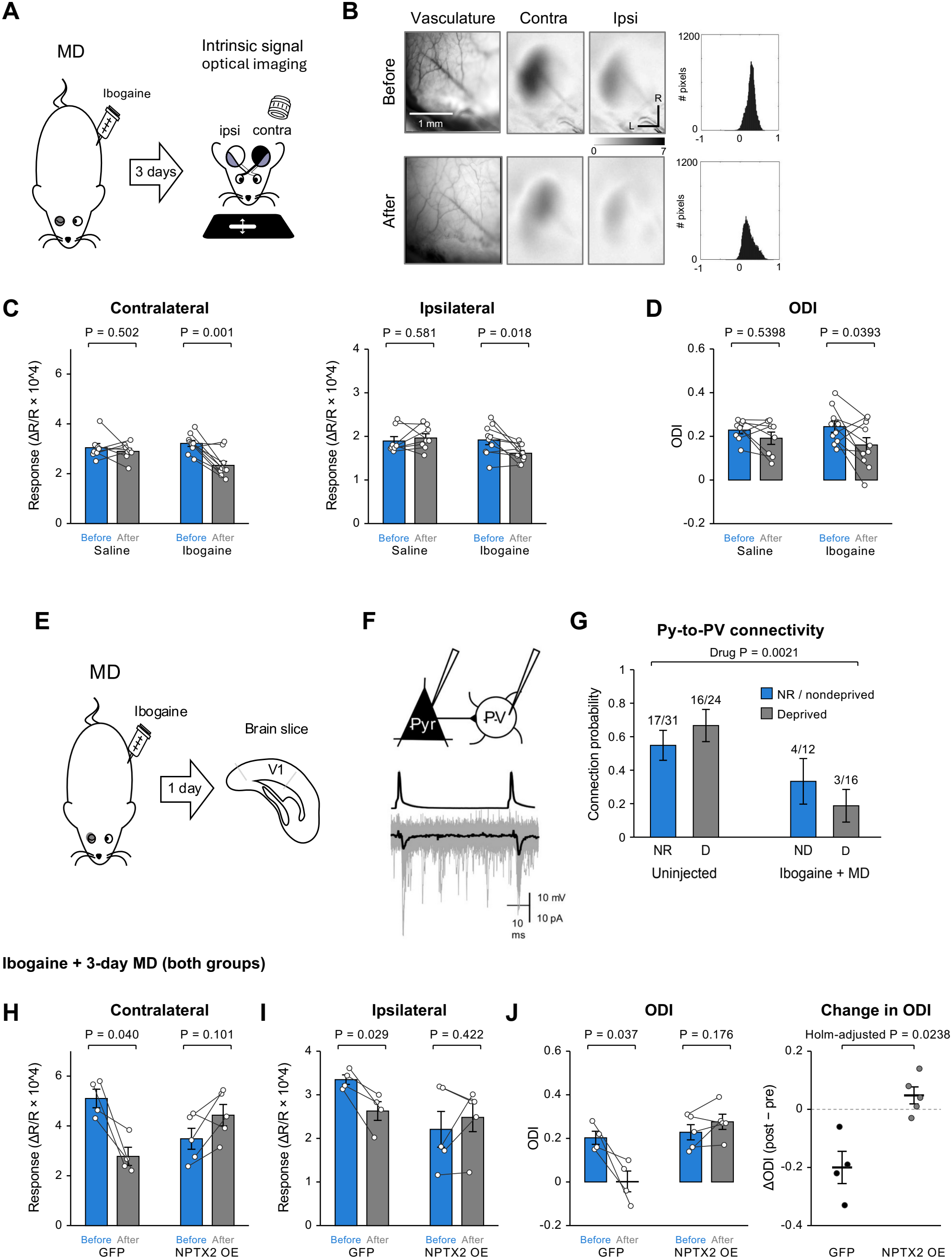
NPTX2 overexpression prevents the ocular dominance shift after ibogaine and deprivation. **a,b,** Three-day monocular deprivation (MD) and intrinsic-signal imaging of binocular V1 (a). Vasculature, eye-specific response maps and pixel-wise ocular dominance index (ODI) distributions (b). Scale bar, 1 mm. **c,** Paired contralateral and ipsilateral responses (saline, n = 8 mice, ibogaine, n = 10). Two-sided paired t-tests gave P = 0.502 and 0.581 for saline and 0.00144 and 0.0176 for ibogaine. **d,** ODI before and after MD. Drug-by-time interaction, F(1,16) = 0.9267, P = 0.3501. Šídák-adjusted pre–post P = 0.5398 for saline and 0.0393 for ibogaine. Between-group ODI changes are in Extended Data Fig. 1e. **e,f,** One-day MD schedule (e), paired-recording configuration and responses (f). **g,** Connected/tested Py-to-PV pairs. Uninjected controls comprised normally reared mice (NR, 17/31) and the deprived hemisphere of separate MD mice (D, 16/24). After ibogaine, the nondeprived (ND, 4/12) and deprived (D, 3/16) hemispheres came from the same four MD mice. Error bars, binomial s.e.m. Logistic-regression likelihood-ratio P = 0.0021 for treatment, 0.778 for deprivation and 0.223 for interaction. **h–j,** Contralateral response (h), ipsilateral response (i) and ODI (j, left) before and after ibogaine and three-day MD in GFP (n = 4) and NPTX2-overexpressing (n = 5) mice. Lines connect measurements in each mouse (paired t-tests). In j (right), points show individual ODI changes (post minus pre, exact permutation P = 0.00794, Holm-adjusted P = 0.0238). Bars show mean ± s.e.m.

In juveniles, loss of local pyramidal-to-PV connections is an early feature of the cortical response to MD.^22^ We therefore made paired recordings from nearby layer 2/3 pyramidal and PV neurons in both V1 hemispheres of four ibogaine-treated adults after one day of MD (Fig. 1e –g). Connections were detected in 4 of 12 pairs in V1 ipsilateral to the sutured eye and 3 of 16 in contralateral V1. In age-matched, noninjected controls, 17 of 31 pairs were connected in normally reared mice and 16 of 24 in contralateral V1 of a separate MD group. A pair-level logistic regression identified lower connection probability after ibogaine (P = 0.0021). Thus, the sparse connectivity in treated mice extended to both hemispheres.

The reduction in local pyramidal-to-PV connectivity recalled the juvenile response to MD. Because NPTX2 overexpression prevents the juvenile OD shift,^22^ we asked whether it would also prevent the shift in ibogaine-treated adults. In an independent cohort, intrinsic-signal imaging guided expression of GFP or NPTX2 in binocular V1 (Extended Data Fig. 1d). After ibogaine and three days of MD, ODI shifted toward the open eye in GFP controls (mean change, −0.200, n = 4). NPTX2-overexpressing mice showed no such shift (+0.048, n = 5, Fig. 1h–j). The between-group difference in ODI change was +0.248 (Holm-adjusted P = 0.0238, Fig. 1j, right). Increasing NPTX2 expression in adult V1 thus prevented the response to deprivation observed during ibogaine treatment.

### Ibogaine rapidly reduces synaptic NPTX2 and increases microglial uptake of PV postsynaptic material

The overexpression experiment raised the question of what happens to synaptic NPTX2 immediately after ibogaine. We followed NPTX2 fused to superecliptic pHluorin (NPTX2-SEP) in pyramidal neurons by longitudinal two-photon imaging in awake V1 (Fig. 2a). The pH-sensitive reporter fluoresces when exposed extracellularly and thus tracks surface-associated NPTX2.^20^ Punctum number and summed volume fell within 10 min of ibogaine, remained below saline values through 1 h and approached pretreatment levels by 3 h (n = 8 mice per group, Fig. 2b). A similar loss occurred in primary somatosensory cortex (S1), where both measures were lower after ibogaine at 10 min, 30 min and 1 h (n = 5 saline-treated and 6 ibogaine-treated mice, Extended Data Fig. 2a,b). The rapid decline in surface NPTX2 across both regions is consistent with synaptic shedding.

**Figure 2.**
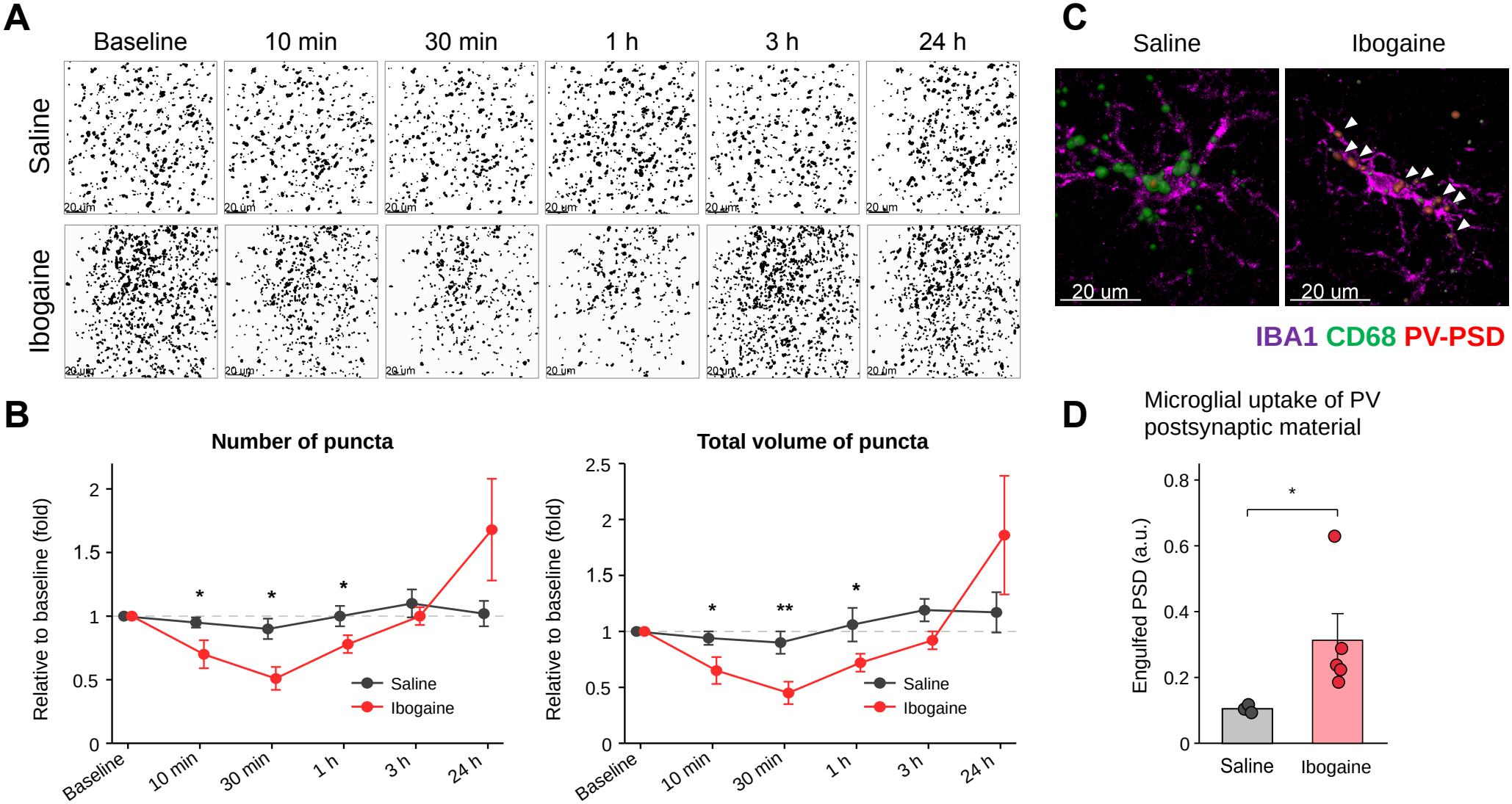
Synaptic NPTX2 loss and microglial uptake of PV postsynaptic material. **a,** Longitudinal NPTX2-SEP images in awake V1 at baseline and 10 min, 30 min, 1 h, 3 h and 24 h after saline or ibogaine. The reporter follows the surface-associated NPTX2 pool. Scale bars, 20 µm. **b,** Punctum number and summed volume as fold baseline (n = 8 mice per group, mean ± s.e.m.). Two-sided Mann–Whitney U tests were applied at each time point without multiplicity adjustment. Number P values were 0.0281, 0.0104 and 0.0499 at 10 min, 30 min and 1 h; volume P values were 0.0207, 0.0070 and 0.0499. *P < 0.05, **P < 0.01. **c,** Confocal images at 1 h showing IBA1-positive microglia, CD68-positive lysosomal compartments and PV-targeted PSD95 FingR–tdTomato. Arrowheads indicate PSD signal within overlapping compartments. Scale bar, 20 µm. **d,** Animal-level engulfment index after saline (n = 3 mice) or ibogaine (n = 5 mice). PV-associated PSD volume within CD68 isosurfaces was divided by CD68 volume and then total PV-associated PSD volume. At least three fields were aggregated per animal. Bars show mean ± s.e.m. Two-sided Mann–Whitney U test, *P < 0.05.

To ask whether loss of surface NPTX2 coincided with remodeling of excitatory inputs onto PV cells, we labeled endogenous PSD95 in these cells with a PSD95 FingR fused to tdTomato. Three-dimensional imaging localized the labeled postsynaptic material within CD68-positive compartments of IBA1-positive microglia. At 1 h, the normalized volume of PV-associated postsynaptic material within these compartments was higher after ibogaine than after saline (saline n = 3, ibogaine n = 5, Fig. 2c,d).

Psilocybin and MDMA also reopen the social reward learning critical period,^1^ prompting us to ask whether they share ibogaine’s acute effect on surface NPTX2. In exploratory cohorts, psilocybin produced a delayed decrease that was largest at 3 h, when punctum number and volume had already approached baseline after ibogaine (Extended Data Fig. 3a–c). After MDMA, both measures dipped at 30 min, with little sustained change (Extended Data Fig. 3d). The early, transient loss seen after ibogaine led us to examine how cortical activity regulates NPTX2 retention.

### PV activity bidirectionally regulates NPTX2 retention

Reduced PV recruitment accompanies the early disinhibitory response to deprivation.^6,22^ We therefore asked whether PV activity regulates retention of NPTX2 released by pyramidal cells. PV-Cre mice expressed inhibitory hM4Di or excitatory hM3Dq DREADDs together with pyramidal NPTX2-SEP. Activation of hM4Di with clozapine N-oxide (CNO) rapidly and reversibly reduced punctum number and volume (n = 4 mice per group, Fig. 3a–c). Conversely, hM3Dq activation promoted retention and transient accumulation (n = 4 per group, Fig. 3d–f). These reciprocal responses demonstrate that postsynaptic PV activity regulates surface-associated NPTX2.

**Figure 3.**
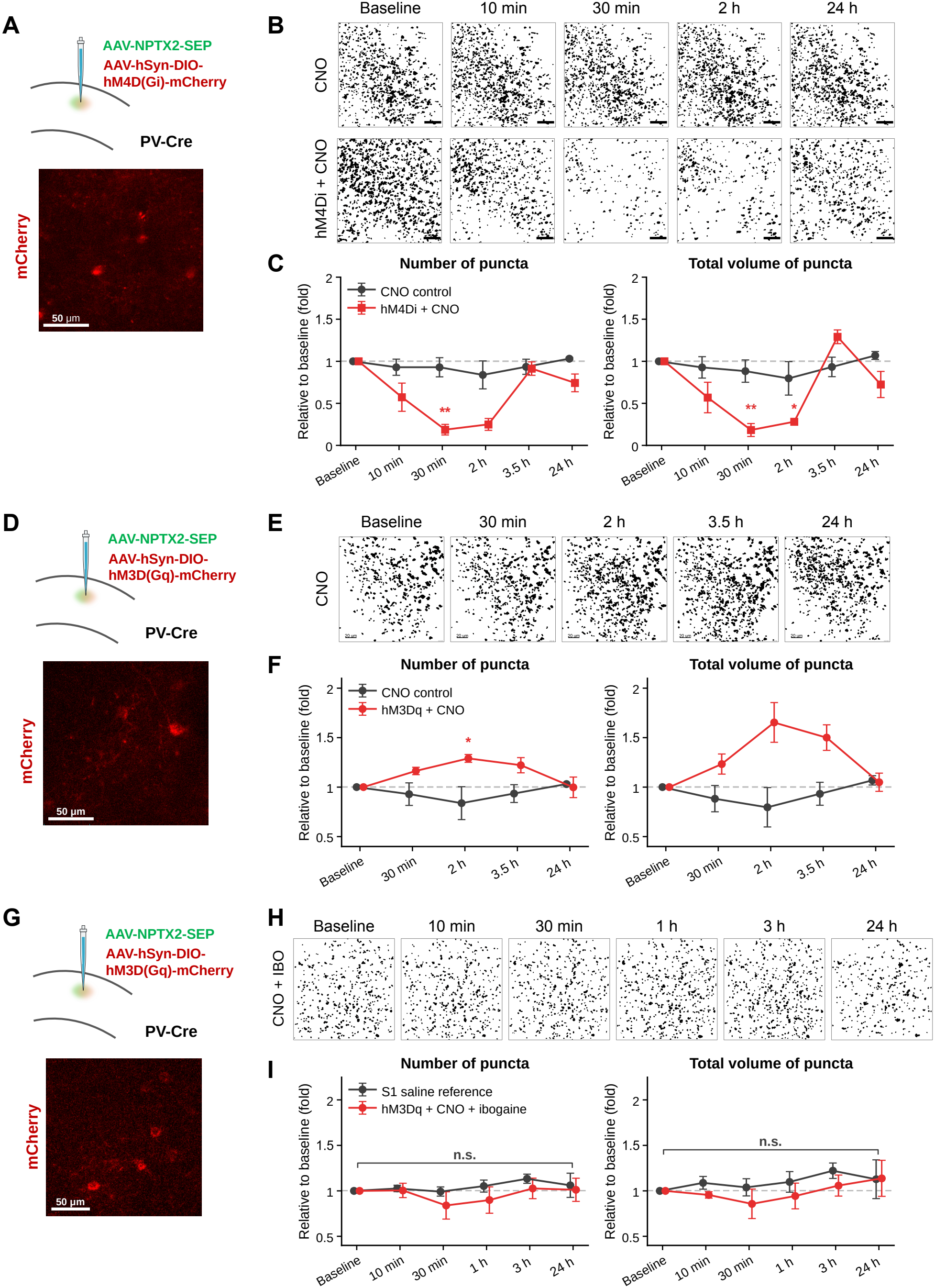
PV activity supports synaptic NPTX2 retention. **a,b,** PV-Cre-dependent hM4Di-mCherry and pyramidal NPTX2-SEP strategy and representative fields. Scale bar, 50 µm. **c,** Punctum number and volume after CNO with or without hM4Di (n = 4 independent animals per group). **d,e,** hM3Dq strategy and representative fields. **f,** hM3Dq+CNO versus the same CNO controls shown in c (n = 4 independent animals per group). **g,h,** hM3Dq with co-administered CNO and ibogaine. **i,** hM3Dq+CNO+ibogaine (n = 4 mice) and the S1 saline reference (n = 5 mice). Fold-baseline values are mean ± s.e.m. For i, two-sided exact label permutation of each mouse’s mean across five post-baseline times gave P = 0.3254 for number and 0.4206 for volume. Panels c/f used two-sided one-sample t-tests against baseline and Welch tests with Holm correction. Available observations were used at each categorical time; no missing value was interpolated. n.s., not significant; *P < 0.05, **P < 0.01.

In hM3Dq-expressing mice given CNO and ibogaine together, NPTX2 measures remained near baseline (n = 4, Fig. 3g–i). Mean post-treatment values did not differ significantly from those in five saline-treated mice imaged in S1 (punctum number, P = 0.3254, total volume, P = 0.4206). This observation is consistent with the retention promoted by PV activation alone.

### Ibogaine reduces coordinated PV firing after pyramidal spikes

The dependence of NPTX2 retention on PV activity led us to ask how ibogaine affected the recruitment of PV cells by local pyramidal neurons. We recorded spikes in awake V1 during successive saline and ibogaine epochs in the same seven mice (Fig. 4a–c and Extended Data Fig. 4a,b). Autocorrelograms, firing rates and spike waveforms distinguished 109 putative pyramidal (Py) and 60 putative PV units (Fig. 4d,e and Extended Data Fig. 4c–h). In some pairs, a narrow peak in the spike cross-correlogram (CCG) indicated an increased probability of PV firing within 5 ms of a preceding Py spike (Fig. 4f and Extended Data Fig. 4i,j).

**Figure 4.**
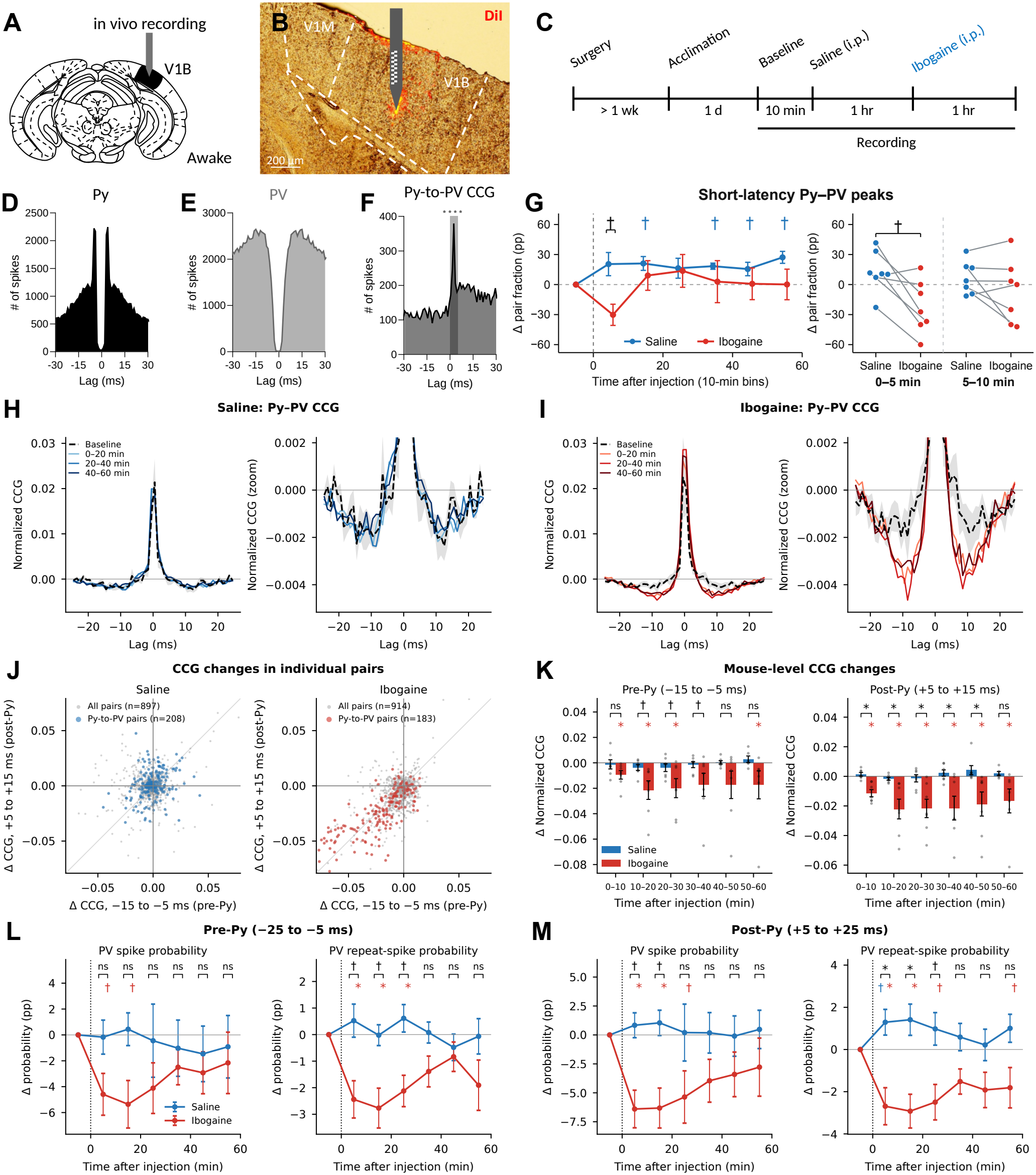
Temporal coordination of Py and PV spiking in awake V1. **a–c,** Probe placement, DiI-labeled track and recording sequence in seven awake mice. Scale bar, 200 µm. **d,e,** Autocorrelograms of putative pyramidal (Py) and PV units. **f,** Py-to-PV cross-correlogram (CCG). Positive lags denote PV spikes after Py spikes. ****P < 0.0001, Bonferroni-corrected Poisson test. **g,** Change in the percentage of selected pairs meeting short-latency peak criteria. Each change is relative to the pre-injection baseline of matching duration. Left, 10-min windows. Right, lines connect the same mouse across conditions in each 5-min window. **h,i,** Normalized CCGs for pairs selected by a Py-leading peak per epoch (208 saline, 183 ibogaine). Dashed lines and shading, baseline mean ± s.e.m. Colored lines, successive 20-min intervals. Right, expanded vertical scale. **j,** Mean post-injection changes before versus after Py spikes per pair. Gray, all eligible pairs (897 saline, 914 ibogaine). Color, selected pairs. **k,** Changes summed over −15 to −5 ms and +5 to +15 ms. Dots represent mice. **l,m,** Changes in PV spike and conditional repeat-spike probabilities above surrogate expectation 5–25 ms before (l) or after (m) Py spikes. In g (left) and k–m, means ± s.e.m. across seven mice (six for saline at 50–60 min). pp, percentage points. Colored symbols denote comparisons with baseline and brackets compare epochs within mice. Two-sided exact sign-flip tests with Benjamini–Hochberg correction across six 10-min or twelve 5-min windows. *q < 0.05, †unadjusted P < 0.05, ns, not significant.

We used the CCG for each full epoch to select Py–PV pairs with a short-latency peak (208 saline, 183 ibogaine) and asked how often the peak was detectable in shorter windows. In the first 10 min, the fraction meeting the peak criteria fell by 30.2 percentage points from baseline after ibogaine and rose by 20.4 points after saline (Fig. 4g). The change was lower after ibogaine than after saline in all seven mice (paired P = 0.0156, q = 0.0938). The same pattern was evident in six of seven mice during the first 5 min (paired P = 0.0313, q = 0.3125). Neither comparison reached significance after correction across time windows.

By 10–20 min after ibogaine, the fraction of pairs meeting the peak criteria averaged 9.1 percentage points above baseline. To ask whether this rebound extended to PV firing beyond the first few milliseconds after a Py spike, we examined the full CCGs of the same pairs. The narrow peak remained visible in the mean CCG, but co-firing declined on either side of it (Fig. 4h–j). At delays of 5–15 ms after Py spikes, the normalized CCG fell below baseline in all six successive 10-min windows after ibogaine, and the reduction exceeded that after saline for the first 50 min (q < 0.05 for each comparison, Fig. 4k). Co-firing 5–15 ms before Py spikes also declined from baseline in four windows, with weaker differences between epochs.

We asked whether the reduction in co-firing reflected fewer PV responses, less repeat firing or both. For each Py spike, we measured the probability of at least one PV spike 5–25 ms later and, given one, the probability of a second spike in that interval. We subtracted the probabilities expected after randomizing Py spike times within each second. In the first 10 min after ibogaine, the excess probabilities of a PV spike and of repeat firing fell by 6.4 and 2.7 percentage points, respectively (q = 0.047 for each versus baseline, Fig. 4m). The reduction in repeat firing also exceeded that after saline in each of the first two 10-min windows (q < 0.05 for each). Repeat firing in the 5–25 ms before Py spikes declined from baseline for 30 min, although the between-epoch difference was less pronounced (Fig. 4l).

This early reduction in PV recruitment occurred without a detectable fall in mean firing rate. During the first 5 min after ibogaine, firing averaged 1.23-fold baseline for Py cells and 1.36-fold for PV cells (unadjusted P = 0.109 and 0.297, respectively, Extended Data Fig. 5a–e,g). Over the first hour, firing rose after saline (1.37-fold and 1.58-fold, respectively). After ibogaine, first-hour rates averaged 0.88-fold and 0.98-fold their own pre-injection baselines (unadjusted P = 0.375 for each, Extended Data Fig. 5f,h). On a longer timescale, Py–PV spike-count correlation (SCC) in 1-s bins dipped briefly and then rose after ibogaine (Extended Data Fig. 5i).

### Ibogaine increases pyramidal calcium activity and reduces ensemble consistency

We then examined how activity was distributed across the pyramidal population in a separate cohort. We tracked individual cells by two-photon calcium imaging in awake V1, with representative maps extending from baseline to 3 d (Fig. 5a). Ibogaine increased the active-cell fraction, event frequency and cell-level maximum deconvolved amplitude in the acute cohort (saline n = 5, ibogaine n = 7, Fig. 5b–e). Treatment-by-time interactions were significant for these measures (P = 0.00249, 0.0446 and 0.00336, respectively), and the amplitude increase remained significant from 5 min to 1 h after within-metric correction. Individual cells showed both increased and decreased event frequency (Fig. 5d). The treatment-by-time interaction for per-event amplitude gave P = 0.0540 (Fig. 5f).

**Figure 5.**
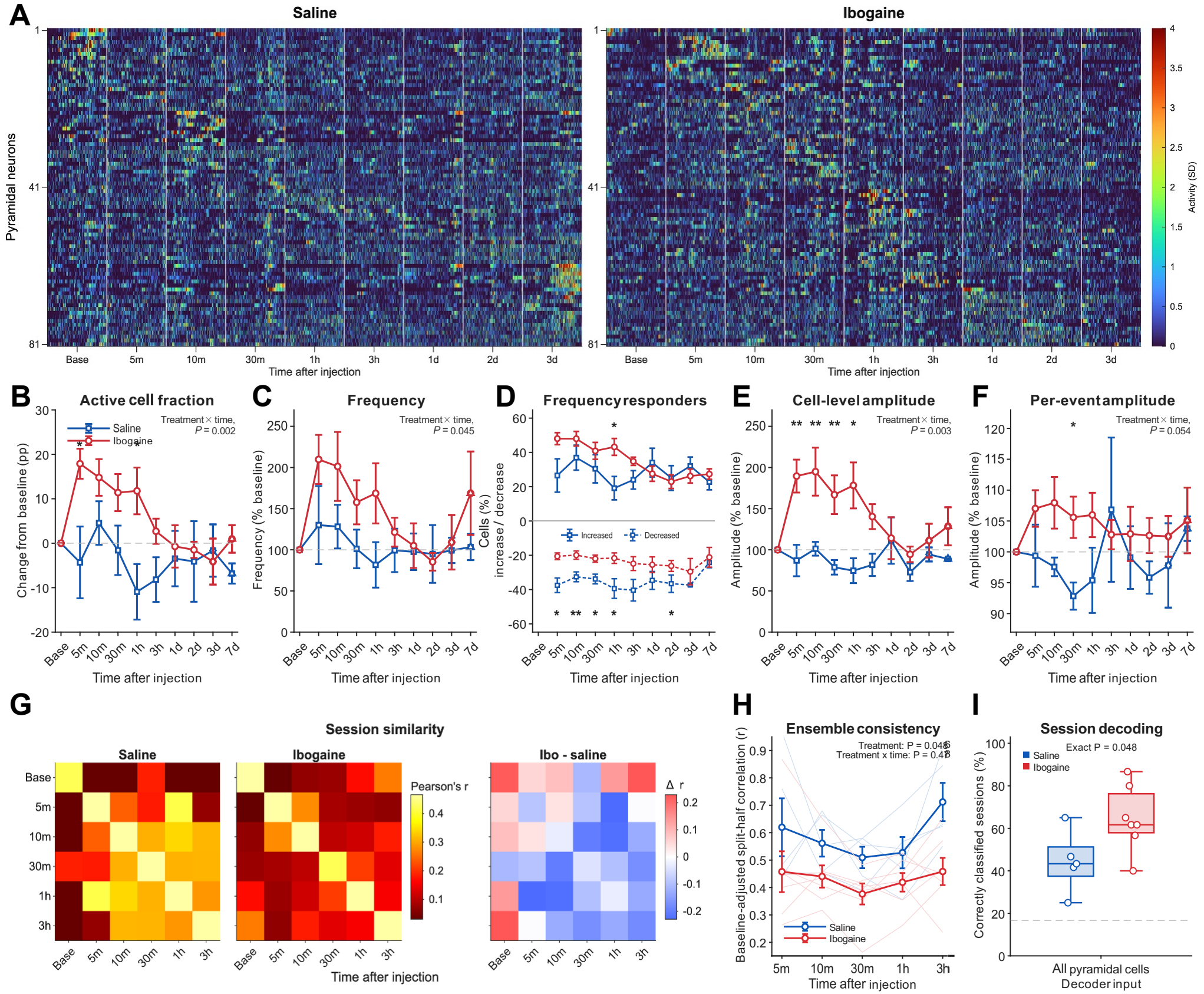
Increased pyramidal calcium activity and reduced ensemble consistency. **a,** Representative calcium-activity heatmaps through 3 d, with neurons ordered by peak-activity session. **b–f,** Change in active-cell fraction (percentage points; b), baseline-normalised event frequency (c), fractions with increased (solid) or decreased (dashed) frequency (d), cell-level maximum deconvolved amplitude (e) and per-event amplitude (f). Treatment-by-time P = 0.00249, 0.0446, 0.00336 and 0.0540 for b,c,e,f, respectively. **g,** Session-similarity matrices, Fisher-z averaged across animals, and ibogaine-minus-saline difference. **h,** Baseline-adjusted within-session consistency: correlation between population event-rate patterns from complementary portions of the same recording (treatment P = 0.0486; interaction P = 0.478); faint lines show animals. **i,** All-eligible-cell session decoding (two-sided exact animal-label permutation, nominal P = 0.0480); chance is 1/6. Boxes show median and interquartile range, whiskers 1.5 times that range, and points animals. Saline/ibogaine n = 5/7 through 3 h, 4/7 at 1–2 d, 2/4 at 3 d and 2/3 at 7 d. Panels g–i compare activity patterns from baseline through 3 h in the acute cohort; separate 3-d and 7-d cohorts provide descriptive late measurements in the broader activity time course. Trajectories show mean ± s.e.m. Pointwise stars in b–f indicate exploratory raw Wilcoxon rank-sum P values; within-metric Benjamini–Hochberg q values will be included in the source data. *P < 0.05, **P < 0.01, ***P < 0.001, ****P < 0.0001.

We next asked whether the same cells consistently accounted for the activity of the population. We compared the pattern of event rates across neurons in complementary segments of each recording and across sessions from baseline through 3 h (Fig. 5g,h). Within-session patterns were less consistent after ibogaine (baseline-adjusted treatment effect, F₁,₃₆.₉₂ = 4.158, P = 0.0486, treatment-by-time interaction, F₄,₄₈ = 0.888, P = 0.478). A decoder using all eligible cells distinguished session identity more accurately after ibogaine (nominal exact P = 0.0480, Fig. 5i), with performance dependent on the number of cells included. Thus, increased pyramidal calcium activity was accompanied by a change in how reliably individual cells participated in the ensemble. Activity measurements at 1–7 d are shown in Fig. 5b–f.

### NPTX2 reaccumulates at persistent and previously undetected sites

The loss of consistency across pyramidal ensembles raised a question about the spatial organization of recovering synaptic NPTX2. In V1, punctum number and summed volume fell to 52% and 46% of baseline at 30 min after ibogaine but reached 101% and 94% at 3 h, respectively (Fig. 2a,b). Did NPTX2 return to the same locations?

To quantify spatial redistribution in registered three-dimensional images, we classified a punctum as distal if it lay at least 9 µm from the nearest baseline punctum (Fig. 6a,b). At 24 h, distal puncta accounted for 58.8% of all puncta after ibogaine and 35.6% after saline (P = 0.0382, q = 0.191 across five time points, Fig. 6c). Among puncta at least 6 µm from the nearest baseline site, the corresponding fractions were 78.7% and 58.3% (q = 0.0245, Extended Data Fig. 6a–d). Distal count, summed volume and integrated fluorescence, each normalized to the corresponding baseline total, were all higher after ibogaine at 24 h (all q ≤ 0.027, Fig. 6d and Extended Data Fig. 7a–c). Distal fluorescence alone reached 80.6% of total baseline fluorescence after ibogaine, compared with 22.8% after saline.

**Figure 6.**
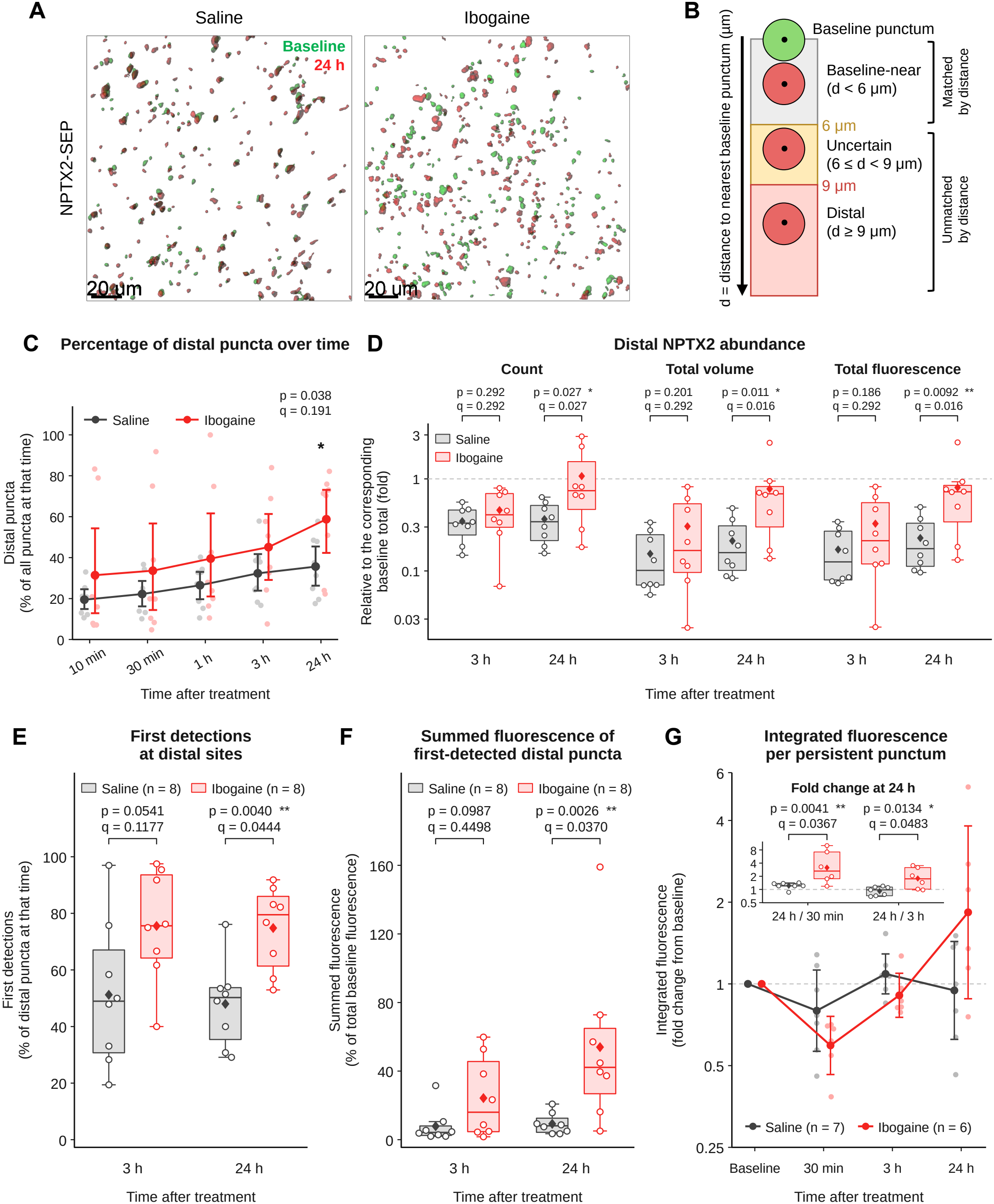
Ibogaine shifts the spatial distribution of NPTX2-SEP puncta at 24 h. **a,** Registered V1 NPTX2-SEP puncta at baseline (green) and 24 h (red). Scale bars, 20 µm. **b,** Distance to the nearest baseline punctum. Distal puncta lie ≥9 µm away. **c,** Distal puncta as a percentage of all puncta at each session. Lines show means with pointwise bootstrap 95% confidence intervals. **d,** Distal count, total volume and integrated fluorescence divided by the corresponding total at baseline. **e,** Percentage of distal puncta with no detection within 6 µm in any earlier image. **f,** Summed fluorescence of the puncta in e as a percentage of total baseline punctum fluorescence. At 3 h, ibogaine and saline means were 75.5% and 51.2% in e and 24.3% and 7.9% in f, respectively. Panels c–f include eight mice per treatment. **g,** Integrated fluorescence at baseline sites matched at 30 min, 3 h and 24 h (seven saline-treated and six ibogaine-treated mice). Lines show geometric means with 95% confidence intervals. Inset, paired changes to 24 h from each reference time. Points represent mice. Boxes show medians and interquartile ranges, whiskers extend to the most extreme values within 1.5 interquartile ranges, and diamonds indicate arithmetic (d–f) or geometric (g) means. Two-sided exact treatment-label permutations compared treatments. *P < 0.05, **P < 0.01 before adjustment. Benjamini–Hochberg q values cover five times (c), three measures per time (d), 11 detection-history comparisons (e), 14 fluorescence comparisons (f) and 18 interval-by-measure comparisons (g).

A site distant from baseline puncta could already have been occupied earlier in recovery. We therefore searched all prior images for a punctum within 6 µm of each distal site. At 24 h, 74.8% of distal puncta after ibogaine were detected for the first time, compared with 48.0% after saline (q = 0.0444, Fig. 6e). The summed fluorescence of these first detections was equivalent to 54.0% of the field’s total baseline punctum fluorescence in the ibogaine group and 9.3% in the saline group (q = 0.0370, Fig. 6f). Median intensity per distal punctum was similar between groups (Extended Data Fig. 7d). Comparing the change from 3 to 24 h gave no clear evidence that the group differences widened over this interval (Extended Data Fig. 6e).

We then followed the original sites, matching each baseline punctum to a reciprocal nearest neighbor less than 6 µm away. After ibogaine, 19.5% of baseline sites had matches at both 10 and 30 min, compared with 43.9% after saline (q = 0.0105). By 24 h, similar fractions had a match at that session (36.9% and 36.2%, respectively). Requiring a match at all five follow-ups reduced these fractions to 5.7% and 16.4% (q = 0.0901, Extended Data Fig. 7e).

We defined persistent puncta as baseline puncta matched at 30 min, 3 h and 24 h. We found them in six of eight ibogaine-treated mice and seven of eight saline-treated mice. From 30 min to 24 h, integrated fluorescence per persistent punctum increased 3.15-fold after ibogaine and 1.22-fold after saline (q = 0.0367). From 3 h to 24 h, after total punctum number and volume had approached baseline, the corresponding changes were 1.79-fold and 0.92-fold (q = 0.0483, Fig. 6g and Extended Data Fig. 8a–f). In each mouse, persistent puncta were larger and had greater integrated fluorescence than distal puncta first detected at 24 h (Extended Data Fig. 8g–i). Thus, NPTX2 accumulated at sites with no earlier detection and continued to build up at a subset of baseline sites.

## Discussion

Direct measurements of responses to each eye revealed an ocular dominance shift after three days of MD in ibogaine-treated mature mice. NPTX2 overexpression in V1 prevented the shift. Ibogaine was previously shown to reopen the critical period for social reward learning in adults.^1^ In the visual system, Acuña et al. found that after ibogaine and four days of MD, the deprived eye had lower optomotor acuity than the open eye, and dendritic spine density was reduced in binocular visual cortex.^24^ Our results connect this renewed sensitivity to experience with an NPTX2-sensitive change in the relative cortical responses to the two eyes. They identify a circuit process through which a drug acting at multiple receptors and transporters could influence the response to sensory experience.^2,3^

Juvenile ODP and the response to ibogaine share sensitivity to synaptic NPTX2. Constitutive NPTX2 deficiency prevents normal ODP despite reduced PV excitation, and diazepam restores it.^21^ In the established juvenile circuit, brief deprivation transiently reduces PV recruitment,^6^ lowers synaptic NPTX2 and eliminates a subset of local pyramidal-to-PV connections.^22^ In adult mice, ibogaine produced a rapid loss of surface NPTX2 during imaging without imposed deprivation. After ibogaine and MD, local pyramidal-to-PV connectivity was low in V1 on both sides, although the OD shift favored the open eye. These results suggest that ibogaine can destabilize inhibitory recruitment across a broader circuit, while the imbalance in input from the two eyes guides the direction of subsequent plasticity.

Regulated cleavage of the membrane anchor NPTXR offers a mechanism by which NPTX2-containing complexes can be shed from the synaptic surface.^18,19^ By 10 min after ibogaine, surface NPTX2 was reduced in both visual and somatosensory cortex. At 1 h, microglia in visual cortex contained more PV-associated excitatory postsynaptic material. NPTX2 binds C1q and restrains complement-dependent microglial synapse loss in a model of neurodegeneration.^23^ A transient loss of synaptic NPTX2 could therefore lift this local restraint on complement activity and favor microglial uptake of material from excitatory contacts onto PV cells.

The early dip in short-latency peak detection coincided with the loss of surface NPTX2 observed in a separate cohort. Because detection depends on how far the peak rises above surrounding activity, this dip could reflect a transient change in the precision of PV firing. The fraction of pairs meeting the peak criteria rebounded within 20 min. Co-firing 5–15 ms after a pyramidal spike remained below baseline throughout the hour, even as correlations between 1-s spike counts rose. Early after ibogaine, PV cells were also less likely to fire repeatedly after a pyramidal spike without a detectable fall in mean firing rate. Together, these observations suggest that local pyramidal activity became less effective at sustaining PV firing beyond the initial short-latency response. In an independent calcium-imaging cohort, pyramidal activity increased while the pattern of activity across individual neurons became less consistent. One possibility is that changing combinations of active pyramidal cells provide less consistent convergent excitation to PV neurons. These observations extend reports of altered hippocampal spatial representations and cortical rhythms after ibogaine^25,26^ and human brain desynchronization after psilocybin.^27^

STDP at excitatory inputs onto PV cells provides a precedent for coordination to influence subsequent synaptic strength. The sign of this plasticity depends on cellular and neuromodulatory conditions,^14,28^ and relative spike timing among convergent pyramidal neurons can modify effective transmission onto interneurons in vivo.^29^ The reciprocal effects of PV suppression and activation on surface NPTX2 suggest a way for recruitment to affect synaptic stability. We propose that poorly coordinated PV recruitment transiently destabilizes NPTX2-bearing contacts, favoring shedding even as firing continues. Manipulating relative pyramidal and PV spike timing while matching firing rates would test this link at identified contacts.

Disinhibition could in turn allow sensory activity to engage immediate early gene programs that reorganize pyramidal ensembles. Reducing inhibition facilitates N-methyl-D-aspartate receptor (NMDAR)-dependent plasticity in visual cortex,^30^ and visual experience induces Arc in an NMDAR-dependent manner.^31^ Arc is required for normal ODP,^32^ and increasing Arc expression restores juvenile-like plasticity in adults.^33^ In motor cortex, learning consolidates ensembles of Arc-expressing neurons.^34^ Homer1a also contributes to experience-dependent remodeling of cortical excitatory inputs^35^ and to long-term memory formation.^36^ These observations suggest how visual experience might refine newly recruited ensembles during the period of reduced inhibitory coordination.

The spatial pattern of recovery helps explain how total surface NPTX2 could approach baseline by 3 h while the probability of local pyramidal-to-PV connections was lower at 24 h in the slice cohort. Recovery could stabilize some inputs while leaving others disconnected. Indeed, NPTX2-SEP fluorescence continued to rise at a subset of baseline sites between 3 and 24 h, even as much of the distal signal at 24 h appeared at locations with no earlier detection. Larger puncta may be easier to follow across sessions, and optical matching identifies positions without resolving individual synaptic partners. Because NPTX2 supports excitatory recruitment of PV cells,^16,17^ tracing the inputs that acquire NPTX2 during recovery would test whether redistribution stabilizes a different set of pyramidal ensembles.

PV interneurons regulate ensemble recruitment and memory consolidation across circuits,^10,11,37^ and selective inhibition can protect established representations from interference.^38,39^ In adult V1, ibogaine may briefly loosen these constraints by disrupting pyramidal–PV coordination and synaptic NPTX2 retention. The model predicts that sensory experience during recovery will influence where inhibitory recruitment is re-established, a possibility consistent with activity-dependent cortical rewiring after psilocybin.^40^ The NPTX2-sensitive shift toward the open eye provides a functional measure of that opportunity for plasticity.

## Methods

### Animals and reporting

Adult C57BL/6J, PV-Cre and PV-Cre;Ai14 mice of both sexes were used as indicated. Animals were P104–P121 in the original intrinsic-signal imaging cohort, P98–P132 for slice-connectivity experiments, 3–5 months old for NPTX2 and calcium imaging, and 10 weeks old at surgery for awake silicon-probe recordings. Unless otherwise indicated, the original experimental cohorts contained approximately equal numbers of males and females. Mice were group-housed, with no more than five animals per cage, on a 12-h light-dark cycle with food and water available ad libitum. The viral-expression cohort was P97–P121 at baseline imaging; retained GFP mice comprised one male and three females, and NPTX2 mice comprised three males and two females.

Imaging and slice experiments were approved by the Johns Hopkins University Institutional Animal Care and Use Committee, and silicon-probe procedures were approved by the Seoul National University Institutional Animal Care and Use Committee. All procedures complied with institutional and national guidelines. No statistical method was used to predetermine sample size. Intrinsic-signal maps and microglial-engulfment images were analysed with the investigator blinded to treatment; other analyses used the criteria described below, with exclusions described in the relevant Methods.

### Drug administration

Ibogaine hydrochloride (catalogue no. 7260-001; US National Institute on Drug Abuse Drug Supply Program) or volume-matched saline control was administered intraperitoneally at 40 mg kg⁻¹ in 200–250 µl. Controlled substances were handled under institutional authorization. CNO (Sigma-Aldrich, catalogue no. C0832; 5 mg kg⁻¹, intraperitoneal) was used for chemogenetic manipulation. Psilocybin (catalogue no. 7437-001; US National Institute on Drug Abuse Drug Supply Program; 1 mg kg⁻¹) and MDMA (gift from Gül Dölen; 10 mg kg⁻¹) were administered intraperitoneally in cross-compound imaging experiments.

### Monocular deprivation

For intrinsic-signal imaging, the eye contralateral to the imaged hemisphere was deprived. For slice recordings, both hemispheres were sampled in the ibogaine-treated mice after closure of one eye. The eyelid was closed under brief isoflurane anaesthesia (2–3% for induction and 1.5% for maintenance). The lid margins were trimmed and apposed with sutures, and topical antibiotic ointment was applied. In the drug-treated cohorts, ibogaine or saline was administered 15 min before monocular deprivation (MD). Sutures were inspected daily; animals were excluded if the eye reopened or showed signs of infection. MD continued for three days before the second intrinsic-signal session and for one day before slice recording.

### Intrinsic-signal optical imaging

Intrinsic-signal imaging was performed before treatment and after three days of MD using established procedures.^22^ Mice were anaesthetized with isoflurane (2–3% for induction and 0.7– 1.2% for maintenance) and chlorprothixene (2 mg kg⁻¹, intraperitoneal). Atropine (0.05 mg kg⁻¹, subcutaneous) was given to reduce secretions, ophthalmic drops were applied, body temperature was maintained at 37 °C and electrocardiographic activity was monitored. Surface vasculature was imaged under 555-nm illumination and intrinsic signals were acquired under 610-nm illumination with a Dalsa 1M30 CCD camera focused approximately 600 µm below the skull.

Visual stimuli were presented on a 1,024 × 768-pixel monitor refreshed at 120 Hz and positioned 25 cm from the mouse. A horizontal bar 2° high and 20° wide spanned the binocular visual field from −5° to +15° in azimuth. We presented the bar to each eye separately, moving it upward and downward for 5 min per direction. Response amplitude and phase maps were obtained by Fourier analysis, and maps from opposite directions were averaged. Maps were smoothed with a 5 × 5-pixel Gaussian kernel. The binocular V1 region of interest was defined from the ipsilateral-eye map at 30% of its peak response. Ocular-dominance index (ODI) was calculated as (C-I)/(C+I), where C and I denote contralateral- and ipsilateral-eye response amplitudes, respectively, and averaged across the region of interest. Analysis was performed blinded to treatment.

### NPTX2 overexpression and ocular responses

Adult wild-type C57BL/6 mice of both sexes received AAV2.CamKII.NPTX2-V5 or AAV2.CamKII.GFP injections into right binocular V1 at P85–P104. Intrinsic-signal optical imaging immediately before injection localised binocular V1. The NPTX2 virus titre was 2.81 × 10¹² CG ml⁻¹, and GFP virus was diluted to the same titre. Virus was delivered through a pulled glass micropipette connected by tubing to a Hamilton syringe driven by a Pump 11 Elite syringe pump (Harvard Apparatus). A Kopf stereotaxic micromanipulator positioned the pipette at 10° from the cortical surface normal and a depth of 450 µm. Two injections of 300 nl each were delivered at 30 nl min⁻¹. After each injection, the pipette was immediately withdrawn at 10 µm s⁻¹. After approximately two weeks of expression, post-injection intrinsic-signal imaging was performed at P97–P121, with ocular responses measured before treatment and after three-day MD. Ibogaine dosing and timing followed the original assay. Five mice were initially studied per viral group. Heart rate was monitored during intrinsic-signal acquisition from each eye. To standardise acquisition conditions, one GFP mouse was excluded because its baseline recordings did not meet the heart-rate criterion, leaving four GFP and five NPTX2-overexpressing mice for analysis. GFP fluorescence was confirmed in all controls. ODI was calculated for each animal; group-level ODI was not reconstructed from separately averaged eye responses.

### Slice paired recordings

Paired recordings were made in adult PV-Cre;Ai14 mice. Four ibogaine-treated mice underwent one day of monocular deprivation, with ibogaine given 15 min before eyelid closure. We sampled V1 in both hemispheres of these mice at 24 h. The hemisphere contralateral to the sutured eye was classified as deprived and the ipsilateral hemisphere as nondeprived. Age-matched uninjected controls were normally reared mice and a separate group of mice subjected to one day of MD, in which the deprived hemisphere was sampled. Coronal slices (300 µm) containing layer 2/3 monocular V1 were prepared after transcardial perfusion with ice-cold, carbogenated dissection solution containing (in mM) 212.7 sucrose, 5 KCl, 1.25 NaH₂PO₄, 10 MgCl₂, 0.5 CaCl₂, 26 NaHCO₃ and 10 dextrose (pH 7.4). Slices recovered for 30 min at 30 °C and for at least 30 min at room temperature in artificial cerebrospinal fluid in which sucrose was replaced by 124 mM NaCl and MgCl₂ and CaCl₂ were adjusted to 1 and 2 mM, respectively. Solutions were continuously equilibrated with 95% O₂ and 5% CO₂.^22^

Nearby pyramidal and tdTomato-positive PV cells separated by 12–24 µm were targeted for paired whole-cell recording. Borosilicate patch pipettes with resistances appropriate for stable whole-cell recording were used and contained (in mM) 130 K-gluconate, 10 KCl, 10 HEPES, 0.2 EGTA, 0.5 Na₃GTP, 4 MgATP and 10 Na-phosphocreatine (pH 7.2–7.3; 280–290 mOsm). PV cells were voltage-clamped at −70 mV, and unitary excitatory postsynaptic currents were evoked by a 2-ms suprathreshold current pulse in the pyramidal cell. At least 20 paired-pulse trials, separated by 50 ms and delivered at 0.1 Hz, were collected to establish connectivity. A pair was classified as connected when repeated stimuli evoked a reproducible short-latency, time-locked excitatory current above baseline noise in the PV cell; pairs showing only failures or no reproducible time-locked response were classified as unconnected. Series resistance was required to remain below 25 MΩ and vary by less than 20%. Signals were filtered at 4 kHz, digitized at 10 kHz and analysed in Igor Pro. No more than eight pairs were recorded from an animal, following the established connection-classification workflow.^22^

### NPTX2-SEP two-photon imaging

Adult mice received a cranial window over V1 or S1 and layer 2/3 injections of AAV-CaMKII-NPTX2-SEP (1–2 × 10¹² genome copies ml⁻¹). The superecliptic pHluorin tag is pH-sensitive and fluoresces when NPTX2 is exposed extracellularly following exocytosis, enabling longitudinal visualisation of surface-associated NPTX2 puncta.^20^ Virus (200 nl per site) was delivered with a Nanoject 3 at three or four sites approximately 250 µm below the cortical surface. Animals recovered for at least two weeks before longitudinal imaging. Awake head-fixed mice were imaged at baseline and at the indicated times after drug administration on a Bruker/Olympus laser-scanning two-photon microscope equipped with a Mai Tai laser and an Olympus XLPLN25XWMP2 25× water-immersion objective. NPTX2-SEP was excited at 920 nm; when a red fluorophore was collected, it was excited at 750 nm. Excitation power was adjusted to obtain unsaturated signal and then held constant within each longitudinal experiment; NPTX2-SEP acquisitions used approximately 1.5-fold the laser power used for GCaMP imaging.

The standard acquisition comprised 37 planes at 5-µm intervals spanning 180 µm, with eight-frame averaging per plane. Blood-vessel landmarks were used to return to the same field. Stacks were concatenated in Fiji/ImageJ 1.54p, corrected for three-dimensional displacement with Correct 3D Drift and adjusted for longitudinal photobleaching by histogram matching before surface segmentation in Imaris 9.3.^20^ In V1, we summarized punctum number and total volume within the registered image series from each mouse and divided each measure by its own baseline value. The same eight mice per treatment group contributed to both the time course in Fig. 2b and the spatial analyses in Fig. 6. Fields passed longitudinal quality control only when vascular landmarks, three-dimensional drift correction and visual inspection supported reliable tracking across analysed sessions; fields with failed registration, excessive motion, poor optical quality, inadequate expression or uncorrectable intensity artefacts were excluded. Cranial windows were 2 × 2 mm. V1 windows were centred 2.5 mm lateral to lambda; S1 windows were centred 3 mm lateral and 1 mm posterior to bregma. S1 experiments otherwise used the same acquisition and analysis workflow.

### Microglial engulfment assay

In V1, excitatory postsynaptic material in PV cells was labelled with an in-house derivative of pAAV-S5E2-FingR-PSD95-mGreenLantern (Addgene plasmid 217533), which uses a genetically encoded fibronectin intrabody to bind endogenous PSD95 selectively in PV cells; mGreenLantern was replaced with tdTomato. One hour after ibogaine or vehicle, mice were transcardially perfused with 4% paraformaldehyde in PBS; brains were cryosectioned at 20 µm and incubated overnight with anti-IBA1 (1:200; FUJIFILM Wako, catalogue no. 019-19741) and anti-CD68 (clone FA-11; 1:200; Bio-Rad, catalogue no. MCA1957) using conditions adapted from Zhou et al.^23^ Confocal stacks of 10–12 optical sections at 1-µm intervals were acquired with a 40× objective on a Zeiss LSM 800 at the Johns Hopkins Neuroscience Imaging Core. All channels were background-subtracted before three-dimensional segmentation. Isosurfaces were generated for CD68-positive lysosomal compartments associated with IBA1-positive microglia and for PV-PSD-tdTomato signal; engulfed PV-associated PSD signal was obtained by masking the tdTomato surface with the CD68 isosurface. The engulfment index was calculated as (PV-PSD-tdTomato volume within CD68 / CD68 volume) / total PV-PSD-tdTomato volume. At least three fields were analysed per animal and aggregated to one animal-level value before testing (saline n = 3; ibogaine n = 5); image analysis was performed blinded to treatment.

### Chemogenetic manipulation of PV cells

PV-Cre mice received AAV-hSyn-DIO-hM4Di-mCherry (Addgene 44362-PHPeB) or AAV-hSyn-DIO-hM3Dq-mCherry (Addgene 44361-PHPeB) together with AAV-CaMKII-NPTX2-SEP in S1 or V1, using the injection and post-operative recovery procedures described above. mCherry fluorescence verified targeting. CNO was administered after baseline imaging; CNO and ibogaine were co-administered for the hM3Dq co-treatment experiment. Imaging times were aligned to the midpoint of each z-stack. Windows were excluded prospectively for poor optical quality, inadequate expression or animal-health concerns. Control, hM4Di+CNO and hM3Dq+CNO groups each contained four independent animals. The same CNO controls were used in Fig. 3c,f. No missing time point was interpolated, and available observations were used at each categorical time. For Fig. 3i, we compared the four mice in the co-treatment group with five saline-treated mice imaged in S1.

### Awake silicon-probe recording

Ten-week-old mice were anaesthetized with intraperitoneal Zoletil/Rompun (30/10 mg kg⁻¹), and dexamethasone (1 mg kg⁻¹, subcutaneous) was given before surgery. A cranial window was made over V1B (3.88 mm posterior to bregma, 2.5 mm lateral), a frontal reference screw was implanted and the window was protected with PDMS during one week of recovery. Mice were habituated to head fixation and treadmill locomotion for 30 min on the previous day.

Cambridge Neurotech silicon probes were lowered at 10 µm s⁻¹. Signals were band-pass filtered at 0.1–8,000 Hz and digitized at 32 kHz with a Digital Lynx system. The probe track was verified by DiI fluorescence in 30-µm sections. We clustered units with MountainSort5 through SpikeInterface and assigned putative Py and PV classes manually from autocorrelogram shape. Firing rate and spike waveform trough-to-peak duration characterized the two classes (Extended Data Fig. 4c–h). All seven mice contributed continuous recordings spanning a 10-min baseline, saline injection and, approximately 1 h later, ibogaine injection (recordings 10–16). We compared epochs within each mouse. Individual Py–PV pairs did not have to meet the selection criteria in both epochs.

### Spike timing and PV firing around pyramidal spikes

For Fig. 4g–m, we identified short-latency Py-to-PV peaks separately for each epoch, from 10 min before injection until the next injection or recording end. We required distinct recording sites and ≥100 spikes per unit. With lag defined as PV minus Py spike time, we excluded zero lag and tested four 1-ms bins centered at +1 to +4 ms (0.5–4.5 ms) against a hollowed Gaussian expectation (s.d., 10 ms, hollow fraction, 0.6). We corrected one-sided Poisson mid-P values by Bonferroni across bins and Benjamini–Hochberg across pairs per epoch. Peaks required q < 0.05, ≥20 counts in the peak bin and a four-bin mean ≥1.5 times the pooled mean of the outermost 20 bins on each side of the 100-ms CCG. Of 209 saline and 183 ibogaine pairs, one saline pair had <100 Py spikes in the 10-min baseline and was excluded.

For Fig. 4g, we reapplied these criteria in non-overlapping 10-min and 5-min windows, correcting across all eligible candidate pairs per window and epoch. For each mouse we subtracted the percentage of selected pairs meeting peak criteria immediately before injection from that in each subsequent window. Baseline and test windows had equal duration and included the same pairs with ≥100 spikes per unit in both windows, regardless of baseline peak detection. We omitted windows extending past the next injection.

For Fig. 4h–m we analyzed the same eligible pairs in 10-min windows regardless of peak detection in that window. We subtracted the smoothed expectation from each CCG and divided by the number of Py spikes. We averaged adjacent windows for display (Fig. 4h,i). For each pair we subtracted its baseline CCG and summed changes separately at −15 to −5 and +5 to +15 ms. We averaged across available windows per pair (Fig. 4j) or took the median across selected pairs per mouse and window (Fig. 4k).

We estimated the probability of a PV spike and, given one, of a second spike 5–25 ms before or after each Py spike (Fig. 4l,m). We subtracted the mean of 100 surrogates with Py spike times drawn uniformly within each 1-s block, preserving spike counts. For each mouse and window, we took the median change in excess probability across pairs relative to the 10-min baseline.

### Mean firing rates

We averaged firing rates within mouse and cell class in non-overlapping 60-s bins. We expressed rates over the first 5 and 60 min as differences from and ratios to the mean during the 5 min before each injection (Extended Data Fig. 5a–h).

### Spike-count correlation

For all selected pairs (Extended Data Fig. 5i), we calculated Pearson’s r between Py and PV spike counts in 1-s bins, without a baseline SCC threshold. We plotted 5-min windows at their midpoints every 2.5 min, omitting pairs with constant counts in either unit only for that window (207–208 saline and 183 ibogaine pairs). We subtracted each pair’s mean SCC across windows centered at −7.5, −5 and −2.5 min relative to injection to obtain ΔSCC. The last saline window included 3 s after ibogaine in one mouse. We also calculated SCC separately in four consecutive 2.5-min intervals after injection (150 bins each), using the same baseline.

### Two-photon calcium imaging

Pyramidal cells were labelled with AAV-CaMKII-GCaMP8s (1–2 × 10¹² genome copies ml⁻¹; three or four 200-nl injections within the 2 × 2-mm window, avoiding visible vessels) and imaged longitudinally in awake head-fixed animals after 3–4 weeks of expression. Images were acquired at 920 nm with the same 25× water-immersion objective used for NPTX2-SEP imaging, using galvo–galvo scanning at 256 × 256 pixels and 2.85 Hz; excitation power was adjusted to obtain unsaturated GCaMP signal and then held constant across sessions. Spontaneous activity was recorded for 3 min per session from baseline to 7 d. A PV fluorescence channel was acquired in a subset, but this frame rate did not support reliable PV calcium extraction; PV calcium data were therefore excluded from this study. The 3-d and 7-d recordings were obtained from separate late cohorts and were displayed descriptively rather than joined to the early longitudinal inferential cohort.

Motion correction, region-of-interest segmentation and signal extraction were performed with Suite2p v0.11.1.^41^ Cross-session quality control retained pyramidal-cell regions only when longitudinal registration succeeded and signal and motion criteria were met; metric-specific normalisation and animal-level aggregation were applied before inference. Deconvolved events were defined as S_deconv > 1.5; a cell was active when at least three samples exceeded this threshold in a session. Event frequency, active-cell fraction, maximum event amplitude and supra-threshold event amplitude were first summarised within each animal. Active-cell fraction was plotted as the percentage-point change from each animal’s baseline; frequency and amplitude metrics were expressed as percentages of baseline. Frequency-increased and frequency-decreased cells had event rates above and below their own baseline, respectively; unchanged cells belonged to neither category. The final acute figure retained all five saline and seven ibogaine animals that met these quality criteria, with no further animal exclusion.

Ensemble analyses used the same identified pyramidal cells across baseline, 5 min, 10 min, 30 min, 1 h and 3 h. All five saline and seven ibogaine animals were retained. Each session was divided into ten equal-duration blocks; each cell’s block value was the number of deconvolved samples exceeding 1.5 divided by block duration. Cells with at least three suprathreshold samples in any acute session were eligible; the implemented fallback retained all QC cells if fewer than eight were eligible. For each animal, within-session consistency was the Pearson correlation between population vectors averaged across complementary sets of five blocks. All 126 unique balanced splits containing block 1 were evaluated, and correlations were averaged after Fisher-z transformation and back-transformed. Cross-session matrices used the corresponding cross-half correlations between sessions, averaged over both orientations, and were Fisher-z averaged across animals within each group. The difference matrix was ibogaine minus saline in correlation units and was descriptive. For the plotted baseline-adjusted consistency, each post-baseline correlation was adjusted to the pooled mean baseline by subtracting the fitted baseline coefficient times the animal’s centred baseline value. Session decoding used a leave-one-block-index-out nearest-centroid classifier: one block index from every session was held out per fold, cell features were standardised using training data only, and population vectors were centred and L2-normalised before classification. All eligible cells were used in the plotted decoder. Cell-count-matched and training-fold five-component PCA analyses assessed sensitivity to feature dimensionality; shuffled labels were permuted within block index.

### Spatial distribution and longitudinal matching of NPTX2-SEP puncta

We used the three-dimensional centroids of segmented puncta in the registered V1 stacks. For each punctum at a follow-up session, we calculated the Euclidean distance d to the nearest baseline centroid. We classified locations as baseline-near (d < 6 µm), uncertain (6 ≤ d < 9 µm) or distal (d ≥ 9 µm). The cutoffs were informed by reciprocal nearest-neighbor distances in early saline images (Extended Data Fig. 6b). We expressed distal counts as a fraction of all puncta at that session (Fig. 6c) and, separately, as a fraction of puncta with d ≥ 6 µm (Extended Data Fig. 6c). We repeated the latter comparison across seven pairs of cutoffs, from 3/6 to 9/12 µm, keeping the separation at 3 µm.

Distal count, summed volume and summed integrated fluorescence were each divided by the corresponding total for all baseline puncta in that mouse (Fig. 6d). Integrated fluorescence was the sum of voxel intensities within a segmented surface. Mean intensity was the average over those voxels. At 24 h we divided the median mean intensity of distal puncta by the median for all baseline puncta (Extended Data Fig. 7d). These intensities describe relative brightness in histogram-matched images.

For each distal punctum at 3 or 24 h, we searched all earlier images, including baseline, for a centroid less than 6 µm away. A punctum with no such neighbor was classified as first detected at the current session. We divided the number of first detections by the current distal count (Fig. 6e) and their summed fluorescence by total baseline punctum fluorescence (Fig. 6f). The last sampling intervals were 2 h and 21 h, respectively. First detection refers to the imaging schedule and does not date synapse formation.

To follow sites present at baseline, we required a baseline punctum and a follow-up punctum to be each other’s nearest neighbors at a distance <6 µm. Each session was matched directly to baseline. We divided the number of baseline sites matched at that session, or at every session up to that time, by the full baseline count (Extended Data Fig. 7e). Mice with no matches contributed zero.

For the separate analysis of recovery at persistent sites, we required reciprocal matches at 30 min, 3 h and 24 h, spanning the early minimum, recovery and late endpoint (Fig. 6g and Extended Data Fig. 8). Matching at 10 min and 1 h was unrestricted. Seven saline-treated and six ibogaine-treated mice contributed 791 and 238 persistent puncta, respectively. Mice without such sites had no measurable per-site value. For each metric and interval we calculated the log₂ ratio of the two measurements at each site and took the median within each mouse. We back-transformed the mean and pointwise 95% t confidence interval across per-mouse medians. The 24-h comparisons use paired changes at the same sites, calculated directly for each reference time.

### Statistics

We used animal-level summaries for treatment comparisons except where specified for slice pairs. Unit-level comparisons characterized the electrophysiological classes. Values are mean ± s.e.m. for trajectories and bars or median with interquartile range for box plots, as specified in the legends. Paired eye-response amplitudes in Fig. 1c were compared by two-sided paired Student’s t-tests. For ODI in the original cohort (Fig. 1d), we used a two-way repeated-measures ANOVA with drug as the between-animal factor and experience (before or after MD) as the within-animal factor. Šídák correction covered the two within-drug pre–post contrasts. The between-group comparison in Extended Data Fig. 1e tested post-minus-pre ODI changes using the two-sided exact permutation distribution of the absolute difference in group means across all 43,758 assignments of eight saline and ten ibogaine mice. Extended Data Fig. 1a–c also used two-sided paired Student’s t-tests (n = 5; no exclusions). Binary pyramidal-to-PV connectivity was analysed by logistic regression with treatment (uninjected control or ibogaine) and deprivation status as factors. Likelihood-ratio tests assessed the interaction in the full model and the main effects in the additive model. Each recorded pair contributed a binary outcome. Mouse-level clustering was not modelled.

For the independent viral cohort, the plotted analysis excluded GFP mouse 5 as described above. Within each viral group, eye responses and ODI before and after MD were compared using two-sided paired t-tests (Fig. 1h–j). For the between-group comparison in Fig. 1j (right), exact change comparisons enumerated all 126 allocations of nine mice into groups of four and five. ODI was the principal functional endpoint, with contra and ipsi amplitudes as supporting endpoints; Holm correction covered these three comparisons. Raw and adjusted P values were, respectively, 0.00794/0.0238 for ODI, 0.0159/0.0317 for contra and 0.0397/0.0397 for ipsi. The all-animal sensitivity analysis enumerated all 252 allocations of ten mice into groups of five; its ODI-change P = 0.00794. Eye-response change comparisons with all animals gave P = 0.0556 and 0.278. The two cohorts were not pooled. Between-group inference compared changes from baseline. In the all-animal sensitivity analysis, the ODI-change difference was +0.222, whereas eye-response contrasts were sensitive to the exclusion. Both viral groups received ibogaine plus MD; the experiment tested the viral-group contrast under those conditions.

For Fig. 4g,k–m, two-sided exact sign-flip tests compared changes with zero and between epochs within mice, using percentage-point changes (g) or median changes across pairs (k–m). We applied Benjamini–Hochberg correction separately for each measure, lag interval and contrast across six 10-min windows or twelve 5-min windows (only the first two shown in g). Seven mice contributed except in the last saline window of each series and the corresponding paired comparison (six mice).

In Extended Data Fig. 4h we compared unit-level trough-to-peak distributions by a two-sample Kolmogorov–Smirnov test and firing rates by a two-sided Mann–Whitney U test. For Extended Data Fig. 4j we averaged features within each mouse and cell class before calculating the mean and s.e.m. across mice. Units contributing to either or both CCG-selected sets were counted once in the combined summary.

For Extended Data Fig. 5e–h, two-sided exact Wilcoxon signed-rank tests compared ΔHz between epochs within mice or firing-rate ratios against 1, with Holm correction separately for the two between-epoch and four within-epoch tests per interval. For Extended Data Fig. 5i we averaged ΔSCC across pairs per mouse, weighting mice equally. Exploratory two-sided paired t-tests compared epochs across mice with Holm correction over four 2.5-min intervals.

Calcium-imaging trajectories from 5 min to 2 d used linear mixed-effects models with treatment, categorical time and their interaction as fixed effects and animal as a random intercept. Separate 3-d and 7-d cohorts were descriptive and excluded from these models. Pointwise two-sided Wilcoxon rank-sum tests used Benjamini–Hochberg correction across sessions within each metric; the figure’s stars show exploratory raw P values. Baseline-adjusted ensemble consistency used WithinSessionR ∼ BaselineCentered + Treatment*Session + (1|Animal), with baseline centred at the mean across 12 animals and Satterthwaite degrees of freedom. The treatment and interaction F tests gave F₁,₃₆.₉₂ = 4.158, P = 0.04865 and F₄,₄₈ = 0.888, P = 0.4782. Session-decoder accuracy was compared by a two-sided exact permutation test of animal-level mean differences across all 792 allocations of 5 saline and 7 ibogaine animals. The plotted P = 0.04798 is nominal and exploratory, without a confirmatory multiple-testing claim. Cell-count-matched and PCA analyses were supporting robustness checks. Matrix entries, cells and cross-validation folds were not counted as independent animals. Decoder differences were sensitive to cell-count matching and restriction to five principal components; these analyses were interpreted as population-pattern comparisons rather than identification of specific engrams or newly wired contacts.

For Fig. 2b, we compared mouse-level NPTX2-SEP values between treatment groups in V1 at each time point by two-sided Mann–Whitney U tests, without multiplicity adjustment. S1 time courses used two-sided exact animal-label permutation with Holm correction across five post-treatment time points for each metric. Comparisons of psilocybin or MDMA with saline were exploratory and used two-sided Mann–Whitney U tests at time points with data from both groups. Chemogenetic baseline-normalised values were tested against 1 by two-sided one-sample t-tests, and aligned Fig. 3c,f comparisons used Welch tests with Holm correction. Control, hM4Di+CNO and hM3Dq+CNO groups each contained four independent animals. The CNO controls were reused across c and f. Available observations were used at each categorical time without interpolation. For Fig. 3i, we averaged each measure across the five post-baseline time points for each mouse and compared the co-treatment and S1 saline groups by an exact permutation test of mouse labels.

Microglial uptake was compared by a two-sided Mann–Whitney U test after aggregation of fields within each animal.

### Statistics for spatial analyses

Each mouse contributed one value per measure at each time point and was weighted equally. For Fig. 6c–f and Extended Data Figs. 6 and 7, we compared arithmetic means using two-sided exact label permutations across all 12,870 allocations of eight mice per group. Logarithmic axes display untransformed ratios. Pointwise confidence intervals in Fig. 6c and Extended Data Fig. 6d were obtained by resampling mice within groups. For changes from 3 to 24 h, we subtracted the 3-h value from the 24-h value in each mouse. We tested within-group changes by exact sign flips (256 assignments) and between-group differences by permuting labels on the change scores.

Benjamini–Hochberg adjustment covered five time points in Fig. 6c and three measures at each time in Fig. 6d and Extended Data Fig. 7a–c. Figure 6e used 11 detection-history contrasts. Figure 6f used 14 fluorescence contrasts spanning seven spatial categories in each of two intervals (30 min to 3 h and 3 h to 24 h). For Extended Data Fig. 6c,d we adjusted across seven cutoff pairs per session. For Extended Data Fig. 6e we adjusted across ten outcomes for each contrast, including the seven shown and the total, baseline-near and uncertain counts. Extended Data Fig. 7d used three controls (distal intensity, the distal-to-proximal intensity ratio and distal-neighbor enrichment). Extended Data Fig. 7e used five time points for each matching criterion.

For Fig. 6g and Extended Data Fig. 8a–f we compared mean mouse-level log₂ changes by two-sided exact permutation over all 1,716 allocations of the 13 values (one per mouse per comparison). Adjustment covered 18 comparisons (six intervals among four sessions for three measures). We repeated this analysis omitting the one ibogaine-treated mouse with a single persistent site. For Extended Data Fig. 8g–i, we compared class medians within the same image by exact two-sided sign flips of their log₂ ratios. Adjustment covered six comparisons per treatment (three measures at 3 and 24 h). We report Benjamini–Hochberg-adjusted P values as q. Analyses used MATLAB R2023b–R2025b, Prism 10 and Python.

### Use of AI tools

The authors used ChatGPT and Codex (OpenAI) to help structure, draft and edit the manuscript, write code to analyse and plot the experimental data, and arrange figure panels. The authors take responsibility for the analyses, figures, interpretation and final text.

## Data availability

Source data underlying all main and Extended Data figures will be made publicly available before journal publication. Additional imaging, electrophysiology and analysis data will be available from the corresponding authors upon reasonable request, subject to a material transfer agreement where applicable.

## Code availability

All custom code used to analyse NPTX2 imaging and redistribution, silicon-probe recordings, calcium imaging, ensemble activity and ocular dominance will be made publicly available on GitHub before journal publication.

## Acknowledgements

We thank Kellie Tamashiro for controlled-substance acquisition and handling and for providing ibogaine and psilocybin; Edward Sawyer and Gül Dölen for providing ibogaine and MDMA; Hyunjin Shin for preparing ibogaine used in the silicon-probe experiments; and Min Hyeok Chang and Hyung Bae Kwon for advising analysis for synaptic remodelling.

## Author contributions

S.-E.R. and P.F.W. conceptualized and initiated the project. S.-E.R. acquired funding and led the project. S.-E.R. performed and analysed NPTX2-SEP and calcium-imaging experiments, led the formal analyses, supervised the work and wrote the original draft. D.S. performed slice-electrophysiology and ocular-dominance experiments. M.S.K. performed and analysed silicon-probe experiments. T.A. performed ocular-dominance experiments. D.G. analysed Py–PV cross-correlograms and repeated PV firing. M.Sw. performed surgeries and contributed to NPTX2-SEP and calcium imaging. K.C. performed immunostaining. Y.L. performed surgeries and calcium imaging. Y.C. performed ocular-dominance assays and viral delivery. S.K.K. provided resources. A.K. supervised slice-electrophysiology and ocular-dominance studies. S.J.K. supervised silicon-probe studies. P.F.W. acquired funding, directed and supervised the work, and contributed to manuscript revision. All authors reviewed and approved the manuscript.

## Additional information

Correspondence and requests for data and materials should be addressed to Seung-Eon Roh, Sang Jeong Kim or Paul F. Worley.

## Figure legends

**Extended Data Figure 1.**
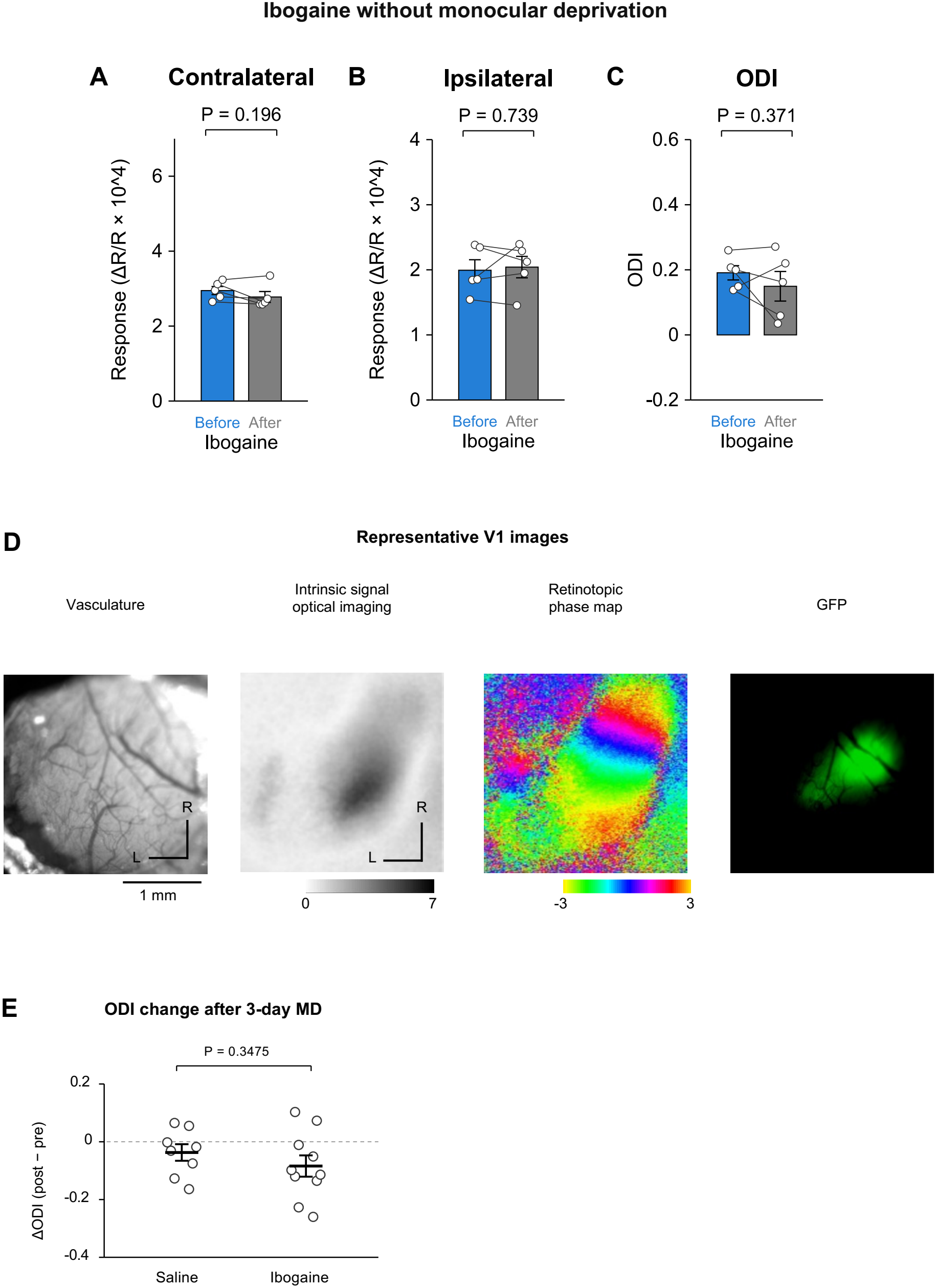
Ocular dominance controls and viral targeting. **a–c,** Contralateral-eye response amplitude (a), ipsilateral-eye response amplitude (b) and ocular dominance index (ODI, c) before and three days after ibogaine without monocular deprivation (MD, n = 5 mice). Lines connect repeated measurements. Two-sided paired Student’s t-tests gave P = 0.196, 0.739 and 0.371, respectively. **d,** Representative V1 images from the viral-expression experiment in Fig. 1h–j showing cortical vasculature, an intrinsic-signal image, a retinotopic phase map and GFP fluorescence. Scale bar, 1 mm. **e,** Change in ODI (post minus pre) for the mice in Fig. 1d after three days of MD. Points represent individual mice (saline, n = 8, ibogaine, n = 10). The two-sided exact permutation test of the difference in mean change gave P = 0.3475. Data are mean ± s.e.m.

**Extended Data Figure 2.**
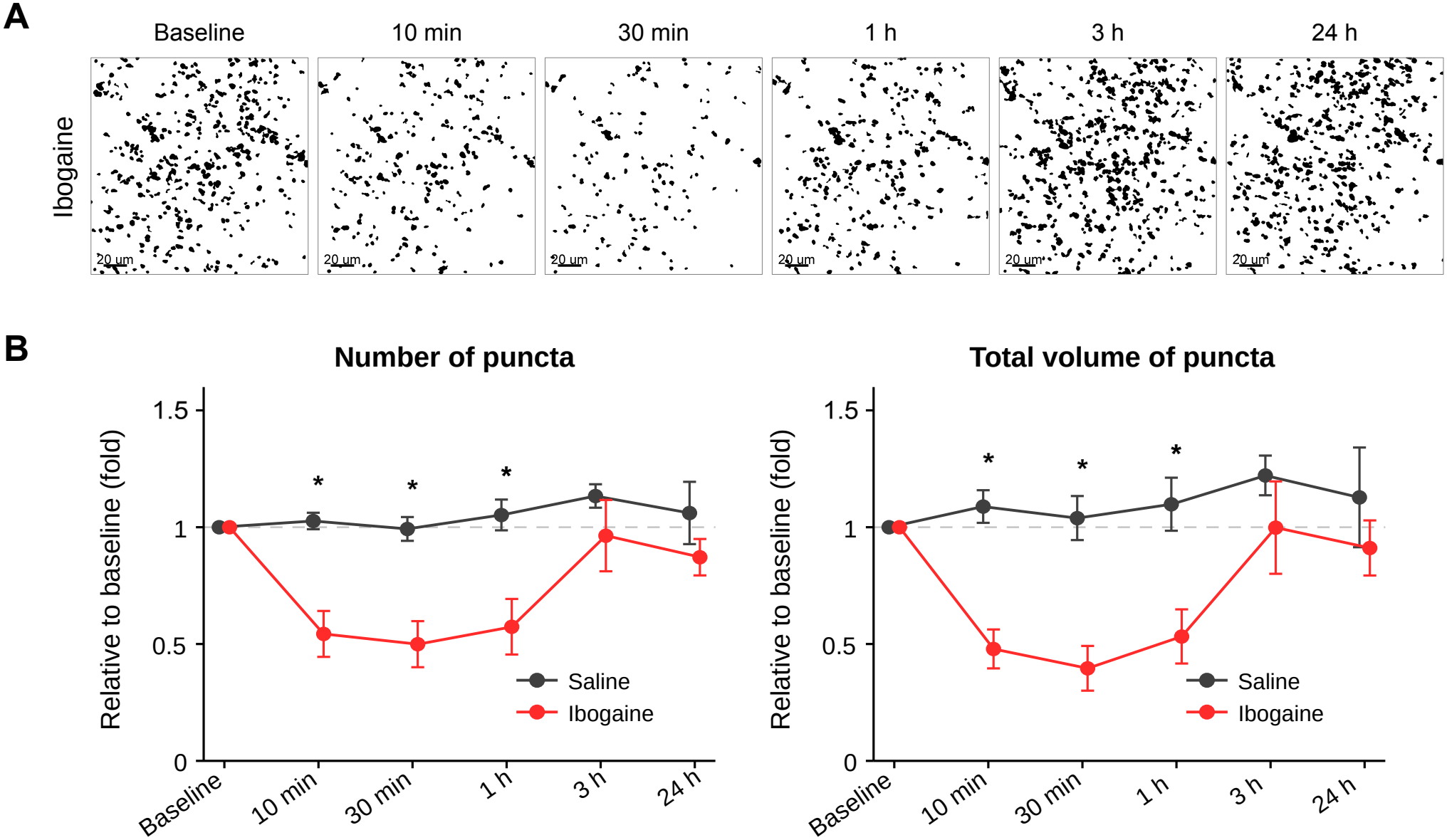
NPTX2-SEP dynamics in primary somatosensory cortex. **a,** Representative longitudinal NPTX2-SEP images in S1 before and after ibogaine. Scale bars, 20 µm. **b,** Punctum number and total volume as fold baseline after saline (n = 5 mice) or ibogaine (n = 6 mice). Data are mean ± s.e.m. Two-sided exact animal-label permutation tests with Holm correction across five time points were used separately for each metric. Adjusted between-group P values for punctum number were 0.0173, 0.0108 and 0.0195 at 10 min, 30 min and 1 h; corresponding values for total volume were 0.0108, 0.0108 and 0.0195. Later comparisons were not significant. *P < 0.05.

**Extended Data Figure 3.**
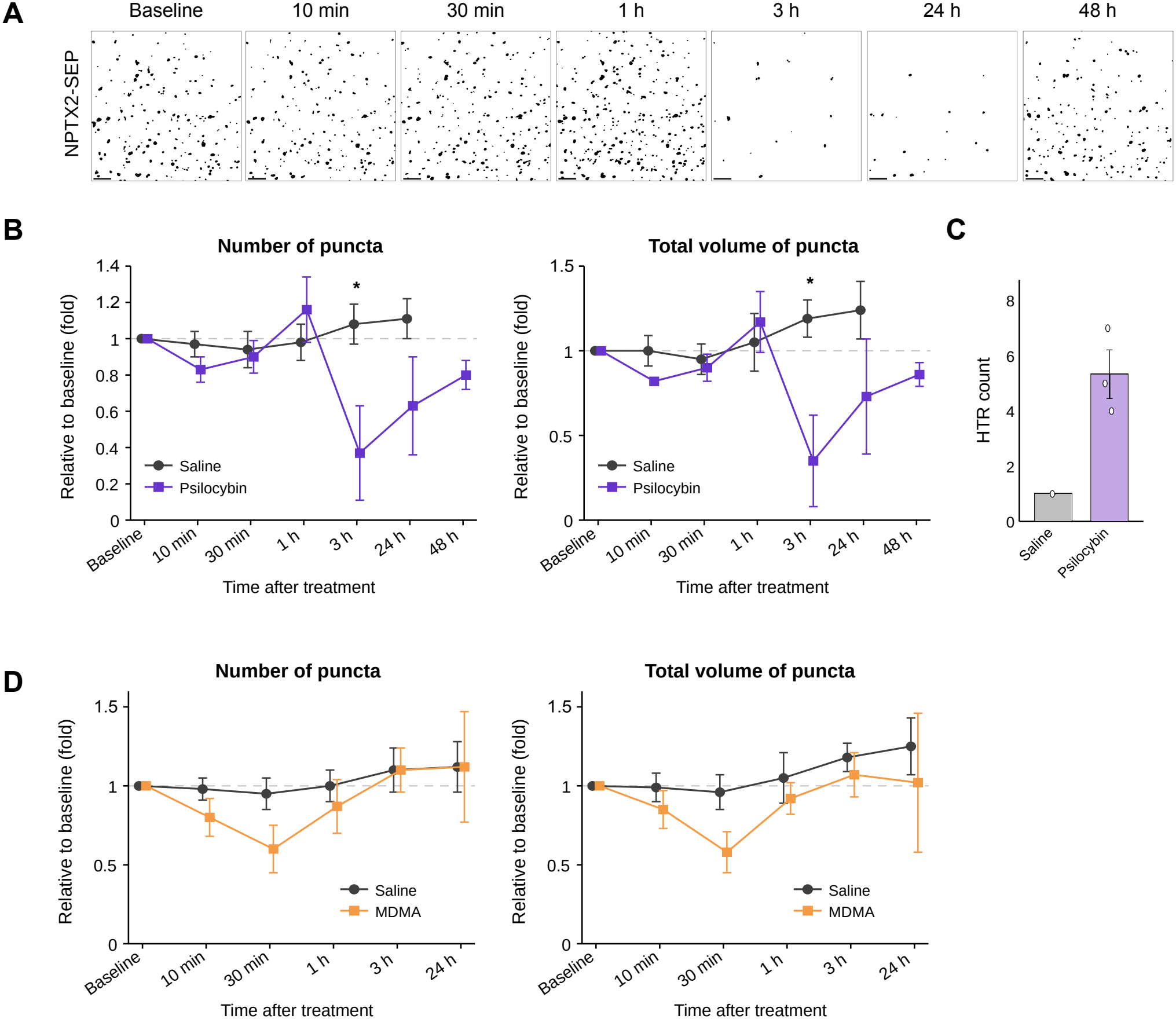
NPTX2-SEP puncta after psilocybin and MDMA. **a,** Representative NPTX2-SEP images before and after psilocybin. **b,** Fold-baseline punctum number and volume after saline or psilocybin (1 mg kg⁻¹, intraperitoneal; n = 3 psilocybin-treated mice); maximal loss occurred at 3 h (two-sided Mann–Whitney U test, raw P = 0.0476 for both metrics). **c,** Head-twitch response counts after saline or psilocybin (one and three observations, respectively). **d,** Fold-baseline NPTX2-SEP punctum number and volume after saline or MDMA (10 mg kg⁻¹, intraperitoneal; n = 3 MDMA-treated mice). MDMA comparisons used exploratory two-sided Mann–Whitney U tests. Data are mean ± s.e.m.; cross-compound comparisons are exploratory.

**Extended Data Figure 4.**
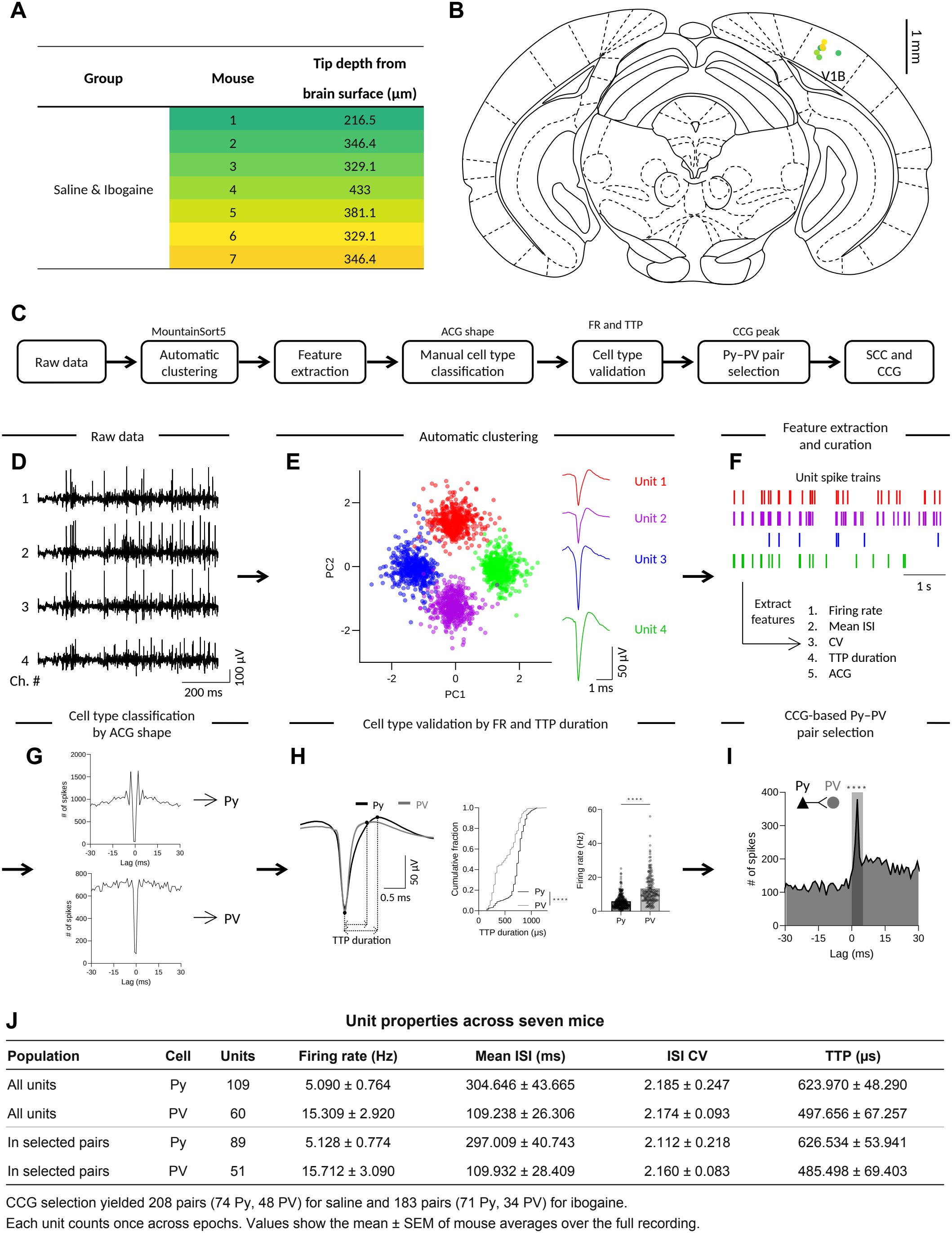
Recording sites, spike sorting and unit properties. **a,b,** Probe-tip depth from the brain surface (a) and histologically verified locations in binocular V1 (b) in seven mice. Scale bar, 1 mm. **c,** Processing from spike sorting to spike-count correlation (SCC) and cross-correlogram (CCG) analyses. **d–f,** Extracellular traces (d), MountainSort5 clusters and waveforms (e), unit spike trains and extracted features (f). **g,h,** Autocorrelogram (ACG) classification (g), representative waveforms and distributions of trough-to-peak duration (TTP) and firing rate (h). Putative pyramidal (Py) and PV units numbered 109 and 60, respectively. Two-sample Kolmogorov–Smirnov test for TTP and two-sided Mann–Whitney U test for firing rate, ****P < 0.0001. **i,** Example short-latency CCG peak used to identify Py-leading pairs (****P < 0.0001, Bonferroni-corrected Poisson test). **j,** Firing rate, mean interspike interval (ISI), ISI coefficient of variation (CV) and TTP for all units and for units in the CCG-selected pairs in Fig. 4g–m. The latter comprised 89 Py and 51 PV units across both epochs, counting each unit once. Values are mean ± s.e.m. across seven mouse averages over the full recording.

**Extended Data Figure 5.**
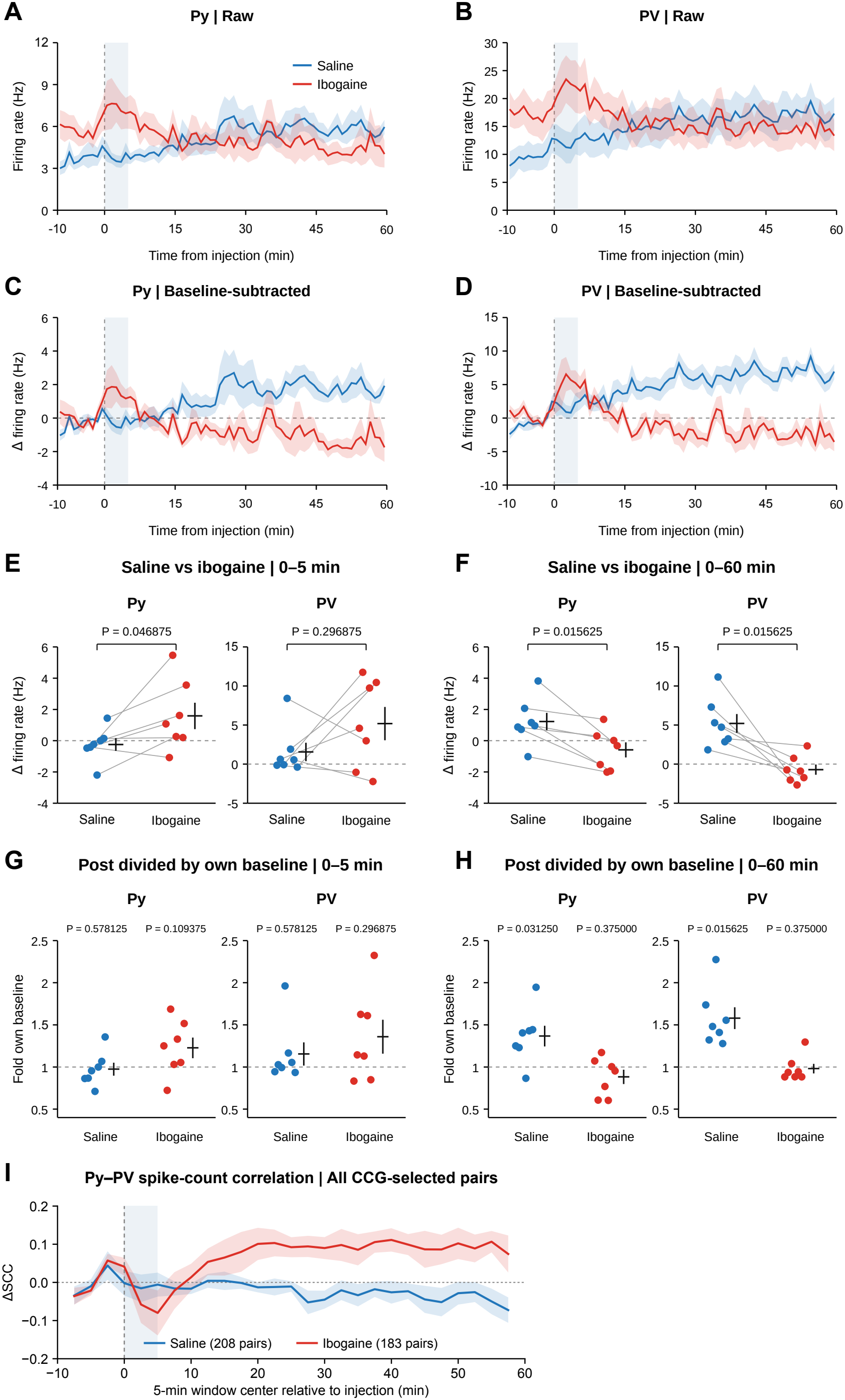
Firing rates and Py–PV spike-count correlations in awake V1. **a,b,** Firing rates of putative pyramidal (Py, a) and PV (b) units in seven mice (recordings 10–16), averaged within each mouse and cell class in 60-s bins. **c,d,** Firing rates after subtraction of the 5-min pre-injection mean. Blue, saline. Red, ibogaine. In a–d,i, curves and shading show mean ± s.e.m. across mice. Dashed vertical lines mark injection and gray bands the first 5 min. **e,f,** Changes from baseline (ΔHz) over 5 min (e) or 60 min (f). Lines connect observations from the same mouse. **g,h,** Firing rates divided by baseline over 5 min (g) or 60 min (h). In e–h, points represent mice and black marks show mean ± s.e.m. Unadjusted P values are from two-sided Wilcoxon signed-rank tests between epochs (e,f) or against 1 (g,h). Holm-adjusted P values for Py and PV were 0.093750 and 0.296875 (e), and 0.031250 for both (f). For saline Py, ibogaine Py, saline PV and ibogaine PV, respectively, adjusted P values were 1.0000, 0.4375, 1.0000 and 0.890625 (g), and 0.093750, 0.7500, 0.0625 and 0.7500 (h). **i,** Change from baseline in Py–PV spike-count correlation (ΔSCC) across all CCG-selected pairs (208 saline, 183 ibogaine). Pearson’s r was calculated from 1-s spike counts in 5-min windows stepped by 2.5 min. In a separate 2.5–5-min analysis, mean ΔSCC was +0.006 after saline and −0.102 after ibogaine (paired t-test, P = 0.0749, Holm-adjusted P = 0.2994).

**Extended Data Figure 6.**
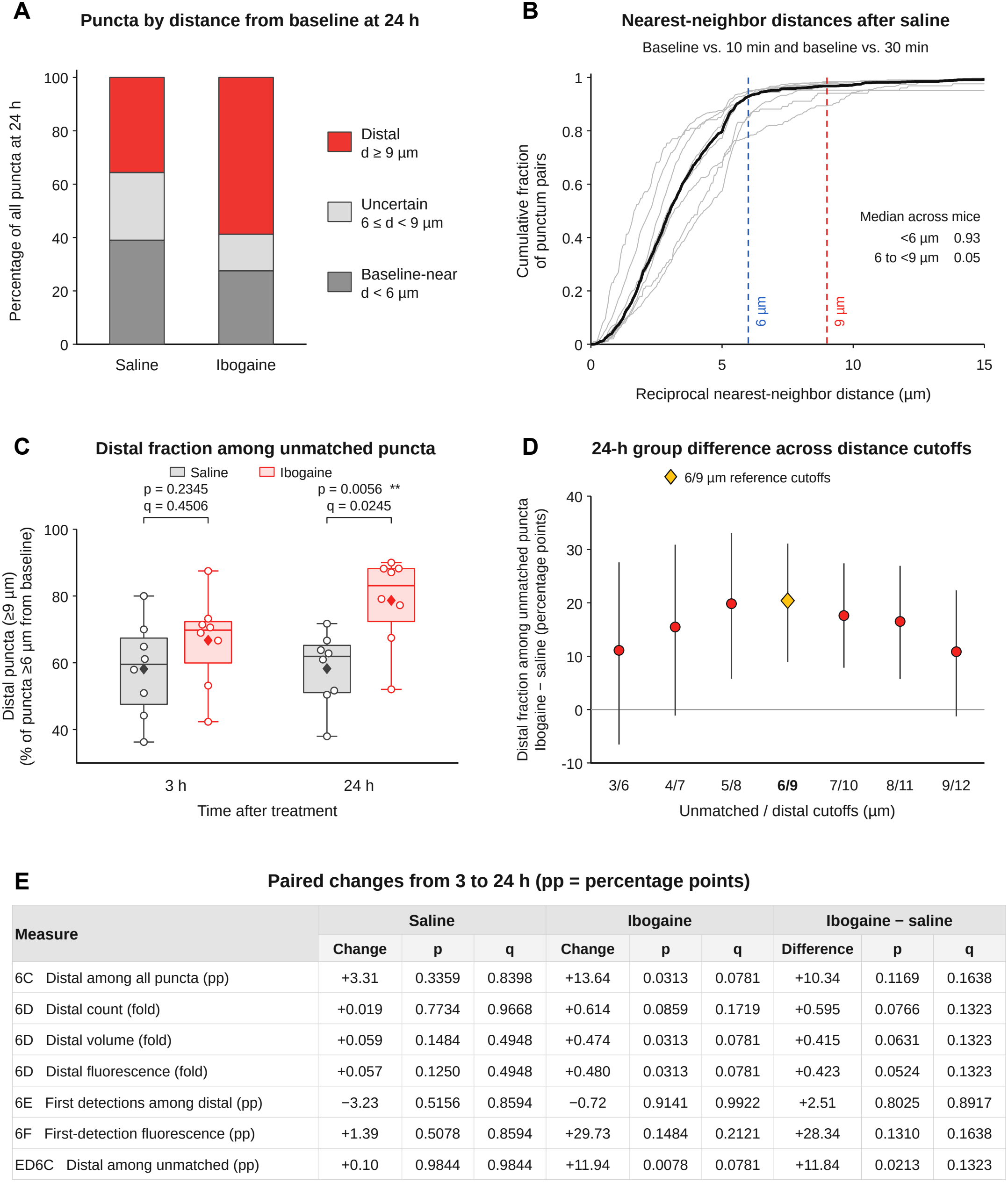
Distance cutoffs and changes in distal NPTX2 from 3 to 24 h. **a,** Mean percentages of 24-h puncta classified by distance d from the nearest baseline site. **b,** Cumulative distributions of distances between reciprocal nearest neighbors in saline-treated mice, pooling baseline comparisons with 10 and 30 min within each mouse. Gray lines represent individual mice and the black line shows the pointwise median. Dashed lines mark the 6- and 9-µm cutoffs. **c,** Percentage of distal puncta (d ≥ 9 µm) among puncta unmatched by distance (d ≥ 6 µm). Circles show mice, diamonds show arithmetic means and boxes show medians and interquartile ranges. Whiskers extend to the most extreme observations within 1.5 interquartile ranges. **d,** Ibogaine minus saline difference in the conditional fraction at 24 h across seven cutoff pairs. Bars show bootstrap 95% confidence intervals. The diamond indicates the reference cutoffs. **e,** Within-mouse changes from 3 to 24 h and the difference in changes between groups. Rows 6C–6F refer to Fig. 6 and ED6C refers to c. pp, percentage points. Eight mice per treatment. Two-sided exact label permutations compared groups and exact sign flips tested changes within groups. Benjamini–Hochberg correction covered seven cutoff pairs per session (c,d) or ten outcomes per contrast (e). **P < 0.01 before adjustment.

**Extended Data Figure 7.**
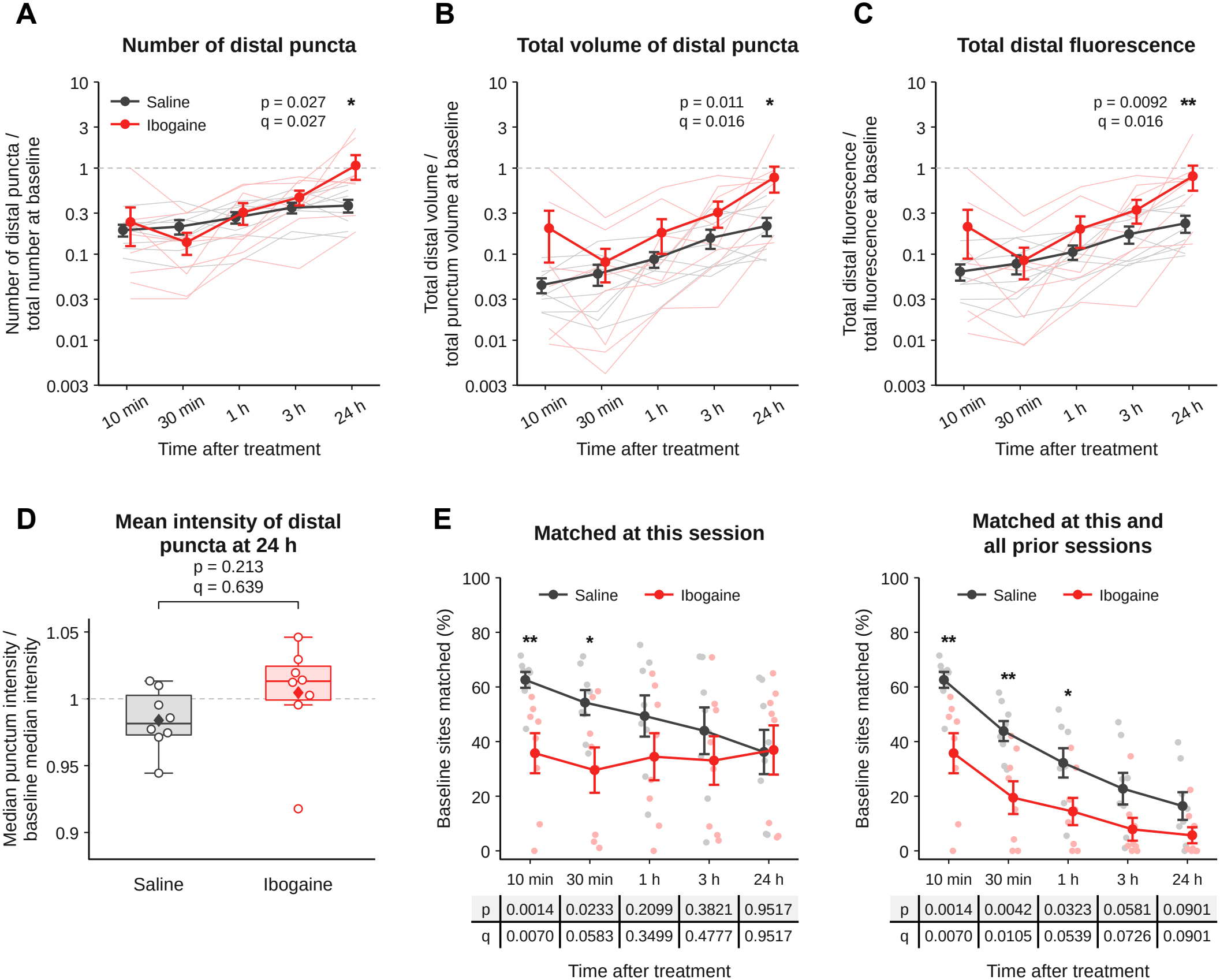
Distal NPTX2 and repeated detection at baseline sites. **a–c,** Distal punctum count (a), total volume (b) and integrated fluorescence (c) divided by the corresponding baseline totals. Thin lines show individual mice. Thick lines show arithmetic means ± s.e.m. on logarithmic axes. The 3- and 24-h data also appear in Fig. 6d. **d,** Median mean intensity per distal punctum at 24 h relative to the median across all baseline puncta. Circles represent mice and diamonds indicate arithmetic means. Boxes show medians and interquartile ranges, with whiskers extending to the most extreme observations within 1.5 interquartile ranges. **e,** Percentage of all baseline sites with a reciprocal nearest-neighbor match <6 µm away at the indicated session (left) or at every follow-up through that session (right). The latter includes all five follow-ups at 24 h. Faint points show mice and lines show means ± s.e.m. Eight mice per group throughout, including mice without matches. Two-sided exact treatment-label permutations with Benjamini–Hochberg correction across three measures per time (a–c), three intensity and spatial controls (d) or five times for each matching rule (e). *P < 0.05, **P < 0.01 before adjustment.

**Extended Data Figure 8.**
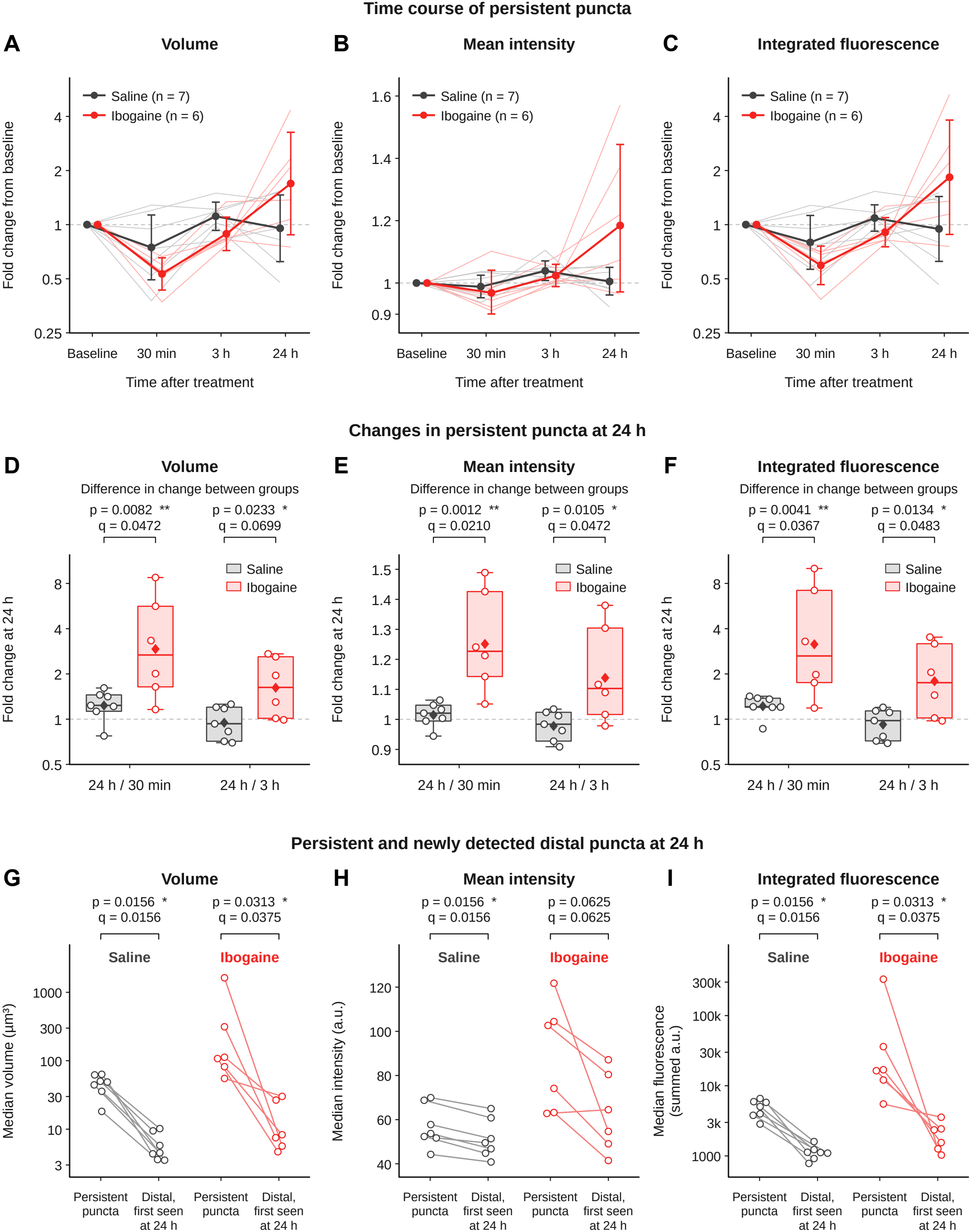
Volume and fluorescence of persistent NPTX2-SEP puncta. **a–c,** Volume (a), mean intensity (b) and integrated fluorescence (c) at baseline sites matched at 30 min, 3 h and 24 h. Thin lines show individual mice. Thick lines show geometric means relative to baseline with pointwise 95% confidence intervals. Panel c uses the same measurements as Fig. 6g. **d–f,** Changes in volume (d), mean intensity (e) and integrated fluorescence (f) from 30 min or 3 h to 24 h. Each circle represents the back-transformed median of paired log₂ ratios within a mouse. Diamonds show geometric means. Boxes show medians and interquartile ranges, with whiskers extending to the most extreme observations within 1.5 interquartile ranges. Two-sided exact label permutations compared groups, with Benjamini–Hochberg adjustment across 18 comparisons. Omitting one ibogaine-treated mouse with a single persistent site preserved the direction of both fluorescence differences in f (q = 0.0795 and 0.100, respectively). **g–i,** Within-mouse medians for persistent puncta and distal puncta first detected at 24 h. Lines pair the two measurements from each mouse. Exact two-sided sign flips tested log₂ ratios of medians, with adjustment across six comparisons per treatment. At 24 h, median punctum intensity was higher at persistent sites in all seven saline-treated mice and five of six ibogaine-treated mice (h). All panels include the same seven saline-treated and six ibogaine-treated mice. Volume and integrated fluorescence use logarithmic axes. a.u., arbitrary units. k, thousands. *P < 0.05, **P < 0.01 before adjustment.

